# Salivary Bacterial Signatures of Central Obesity in Adolescents

**DOI:** 10.64898/2026.12.09.772222

**Authors:** Ritaj Marzouq, Abdulrahman B. Alotaibi, Zaid B. Alkhabbaz, Fatmah Almanea, Shahad A. H. Alsabee, Dalal A. H. Alsabee, Alaa N. Aleid, Rasheeba Iqbal, Mohammad Malik, Aseel Rafat, Hend Alqaderi

## Abstract

**Background/Objectives:** The relationship between the gut microbiome and obesity is well established, with the microbiome influencing both metabolism and inflammation. The oral cavity harbors the second most diverse microbial community in the body and is an accessible, convenient sample; however, the relationship between the oral microbiome and obesity remains understudied, particularly in adolescents. This study aimed to identify salivary microbial taxa associated with central obesity.

**Methods:** Salivary microbial composition was profiled by 16S rRNA sequencing in 141 adolescents and young adults aged 10–21 years in Kuwait. Central obesity was defined by waist circumference (≥80 cm in females, ≥90 cm in males). After a 10% prevalence filter, 214 species-level taxa were modelled by Firth bias-reduced logistic regression adjusted for eleven demographic, clinical, dental and dietary covariates, and each association was decomposed into detection prevalence and abundance among carriers.

**Results:** Sixty-four participants (45.4%) met criteria for central obesity. Six of the 214 taxa were carried forward as associated with central obesity, led by *Prevotella oralis* (OR 1.77, 95% CI 1.17–2.65), *Streptococcus peroris* (1.58, 1.07–2.32) and *Anaeroglobus geminatus* (1.55, 1.05–2.28). All six were enriched in subjects with obesity; the three leading taxa held under every covariate specification and under an alternative waist threshold, and *P. oralis* held additionally under compositional normalization. Decomposition localized the difference to detection rather than abundance: four taxa were detected roughly twice as often in participants with central obesity (Fisher p = 0.007–0.030), whereas abundance among carriers did not differ. Community-level diversity did not differ, indicating a signal carried by specific organisms rather than a whole-community shift.

**Conclusions:** This study identified six salivary taxa, led by *Prevotella oralis*, *Streptococcus peroris* and *Anaeroglobus geminatus*, that are associated with central obesity in adolescents and young adults. Because saliva is simple, noninvasive and cost effective to collect, these taxa are candidates for future longitudinal and interventional studies.

## 1. Introduction

Obesity is among the most pressing pediatric health problems worldwide. Global estimates indicate that roughly one in five children and adolescents is living with overweight or obesity, of whom approximately 8.5% meet criteria for obesity itself [1,2]. The trend is steep: pooled analysis of more than 3,600 population-representative studies places the prevalence of obesity among children and adolescents at around 8% in 2022 against 2% in 1990, and obesity has now overtaken underweight as the dominant form of malnutrition in the majority of countries [3].

Adolescents with obesity face a higher risk of type 2 diabetes, hypertension, and cardiovascular disease, all of which frequently persist into adulthood [4]. Obesity arises from a variety of factors, including caloric intake, sedentary behavior, genetics, stress, and insufficient sleep. More recently, the human microbiome has emerged as an additional factor in metabolic health [4] and, potentially, in weight gain over time [55].

Most of the evidence linking the microbiome to obesity comes from the gut, where shifts in microbial composition are known to influence energy harvest from food and low-grade systemic inflammation [56,57]. The oral cavity, however, harbors the second most diverse microbial community in the body after the gut [5]. The oral microbiome interacts directly with diet and digestion as the first point of contact with food, and these interactions can in turn shape both gut microbial composition and systemic metabolism. It is also far easier to sample than the gut microbiome, making it a more practical, simple and cost-effective target for research and clinical screening.

Research on the oral microbiome and obesity is still emerging. Associations between the oral microbiome and obesity have been reported across several populations, including Kuwait, China, Germany, and Brazil [6–9]. Compared with gut microbiome research, however, studies of the oral microbiome and obesity remain limited, particularly in adolescents [10,11].

To help address this gap, we examined the association between more than 400 oral bacterial species and central obesity in an understudied population of adolescents and young adults. Specifically, this analysis aimed to identify individual salivary taxa associated with central obesity after adjustment for demographic, clinical, dental and dietary confounders.

## 2. Materials and Methods

### 2.1. Study Population

Ethical approval for this study was granted by the Kuwait Ministry of Health, Tufts University, and the Dasman Diabetes Institute in Kuwait. A total of 150 participants were recruited; the study team included a coordinator, licensed dentists, and a phlebotomist. Recruitment took place through diabetes clinics, hospitals, and public schools across Kuwait. Eligibility criteria included being 10 to 21 years of age, of any sex or nationality, and providing informed consent or assent. Individuals with autoimmune conditions other than diabetes, or with cancer, were excluded. Potential participants were approached directly, given a detailed explanation of the study, and enrolled once consent was obtained.

### 2.2. Clinical and Anthropometric Examinations

A comprehensive periodontal evaluation was conducted on the Ramfjord index teeth, proceeding systematically from sextant 1 through 6. Probing depths were recorded at six sites per tooth (mesiobuccal, midbuccal, distobuccal, mesiolingual, midlingual, and distolingual) using a UNC-15 mm periodontal probe. Bleeding on probing and the presence of plaque or calculus were documented electronically. Dental caries was assessed with a mouth mirror and explorer under standardized lighting, and the number of decayed, missing, and filled teeth (DMFT) was recorded according to World Health Organization (WHO) criteria. All examining dentists underwent calibration prior to data collection to minimize inter-examiner variability.

Height, weight, and waist circumference were measured using standardized anthropometric protocols. Waist circumference was measured at the midpoint between the lowest rib and the iliac crest at the end of a normal expiration.

### 2.3. Questionnaire Data

Participants completed an electronic questionnaire on iPads using REDCap software. The survey incorporated validated instruments, including dietary patterns from the Growing Up Today Study (GUTS) questionnaire [52], along with items on sleep behavior [53], smoking [54], physical activity, and medical history.

### 2.4. Sample Collection and Preparation

#### Saliva

Saliva samples were collected using pre-labeled sterile 15 mL tubes. Participants first rinsed with water and swallowed, then provided unstimulated saliva by passive drooling until approximately 4 mL was obtained. Tubes were immediately sealed, wiped with alcohol for disinfection, and transported on ice to the laboratory. All samples were processed the same day according to a standardized protocol, Aliquoted into four 1 mL fractions, and stored at −80 °C until further analysis.

#### Blood

Venous blood samples were collected into sterile tubes containing ethylenediaminetetraacetic acid (EDTA) as an anticoagulant. To maintain analyte stability, plasma separation began within 30 min of collection by centrifuging samples at 1000 × g for 15 min at 2–8 °C. The resulting supernatant was aspirated and processed for downstream clinical and biochemical analyses, with remaining aliquots stored at −80 °C.

### 2.5. DNA Extraction and 16S rRNA Gene Sequencing

Microbial DNA from saliva samples was extracted using the PureLink™ Microbiome DNA Purification Kit (Thermo Fisher Scientific, Waltham, MA, USA) and quantified with a Qubit 4 fluorometer (Thermo Fisher Scientific, Waltham, MA, USA) following the manufacturer’s protocols. For each library preparation, 2.5 µL of purified DNA at 5 ng/µL was used. The bacterial 16S rRNA V3–V4 regions were amplified with primers containing overhang adapters (forward: 5′-TCGTCGGCAGCGTCAGATGTGTATAAGAGACAGCCTACGGGNGGCWGCAG-3′; reverse: 5′-GTCTCGTGGGCTCGGAGATGTGTATAAGAGACAGGACTACHVGGGTATCTAATCC-3′). PCR amplification used the KAPA HiFi HotStart ReadyMix according to the manufacturer’s instructions.

Amplicons (∼550 bp) were verified on an Agilent Bioanalyzer using the DNA 1000 chip and purified with AMPure XP beads (Agilent, Santa Clara, CA, USA). Dual indexing was performed with the Nextera XT Index Kit (Illumina, San Diego, CA, USA). Indexed libraries were normalized, multiplexed (4 nmol per sample), denatured, and diluted to a final concentration of 6 pM, then combined with 5% denatured PhiX control and sequenced on the Illumina MiSeq platform using the MiSeq Reagent Kit V3 (600-cycle), generating 2 × 300 bp paired-end reads.

### 2.6. Bioinformatic Analysis of 16S rRNA Gene Sequencing Data

Sequence data processing was performed using QIIME 2 (Quantitative Insights Into Microbial Ecology 2, version 2020.2) [24]. Raw paired-end sequences were demultiplexed and imported into the QIIME 2 environment using a manifest file mapping sample IDs to their corresponding forward and reverse fast q file paths. Quality filtering, error correction, chimera removal, and dereplication were performed using the DADA2 pipeline within QIIME 2 (qiime dada2 denoise-paired) [25]. Forward and reverse reads were truncated based on interactive quality profiles to optimize merging and ensure high-quality read overlap. Taxonomic assignment was performed on the representative ASV sequences using a pre-trained Naive Bayes classifier via the q2-feature-classifier plugin (classify-sklearn). Sequence reads were classified against the SILVA 138 reference database [26]. Taxonomic distributions were subsequently collapsed across hierarchical levels, including phylum, class, order, family, genus, and species.

### 2.7. Analytic Sample and Outcome Definition

Of the 150 participants recruited, sequencing libraries containing fewer than 1000 retained reads were excluded from the primary microbiome analyses, because this depth is insufficient for reliable characterization of community composition; nine libraries met this criterion, the lowest containing 33, 35, and 42 reads. The primary analytic sample therefore comprised 141 participants. All nine excluded libraries came from participants without diabetes, which is noted as a limitation. Waist circumference was taken from the quality-control-verified record. One participant recorded as 22 years of age was corrected to 21, a documented data-entry error.

Central obesity was defined as a waist circumference of ≥80 cm in females and ≥90 cm in males, applied across the 10–21-year age range. These thresholds follow the definition used in the parent cohort study. They differ slightly from the International Diabetes Federation (IDF) criteria, which use the 90th percentile of a reference population below age 16 and ethnicity-specific adult cut-offs from age 16 [28,29]. In this cohort the two approaches classify participants identically except for the male threshold (90 cm here versus ≥94 cm for adult Europid males), which reclassifies three participants. A sensitivity analysis using ≥94 cm for males is reported in Section 3.4 and Table S6.

Applying the primary definition, participants were stratified into two groups used throughout the analysis and in all figures: a central obesity group (waist circumference at or above the sex-specific threshold) and a no central obesity group (waist circumference below it). Of the analytic sample, 64 participants (45.4%) were classified as having central obesity and 77 as having no central obesity (Table 1). All univariate, regression, prevalence, and diversity analyses reported below were stratified on this waist-circumference-defined grouping.

**Table 1.** Participant characteristics by central obesity status, defined by sex-specific waist circumference thresholds.

| **Variable** | **Central obesity<br>(n = 64)** | **No central obesity<br>(n = 77)** | **p-value** |
|---|---|---|---|
| ***Demographic and anthropometric*** |  |  |  |
| Age (years) | 16.5 ± 2.0 | 16.1 ± 2.4 | 0.093 |
| Female, n (%) | 46 (71.9) | 34 (44.2) | 0.002 |
| Waist circumference (cm) | 97.1 ± 15.3 | 75.6 ± 5.3 | <0.001 |
| ***Clinical*** |  |  |  |
| Diabetes status, n (%) | 44 (68.8) | 59 (76.6) | 0.391 |
| Systolic blood pressure (mmHg) | 120.6 ± 10.0 | 113.7 ± 12.9 | 0.002 |
| Diastolic blood pressure (mmHg) | 78.2 ± 9.0 | 75.8 ± 12.4 | 0.034 |
| Elevated blood pressure, n (%) □ | 32 (50.0) | 33 (42.9) | 0.498 |
| Periodontal disease, n (%) □ | 10 (16.1) | 15 (19.7) | 0.745 |
| DMFT | 6.1 ± 4.8 | 5.7 ± 4.4 | 0.658 |
| ***Lifestyle and dietary*** |  |  |  |
| Current smoker, n (%) □ | 0 (0.0) | 4 (5.2) | 0.126 |
| Daytime napping, n (%) | 46 (71.9) | 41 (53.2) | 0.036 |
| Sport frequency (ordinal, 1–8) | 5.4 ± 2.7 | 5.8 ± 2.6 | 0.434 |
| Fast Food Score □ | 1.9 ± 0.5 | 2.1 ± 0.6 | 0.207 |
| Processed Snack/Sweets Score □ | 2.5 ± 0.5 | 2.6 ± 0.5 | 0.746 |
| Sugary Drinks Score □ | 2.5 ± 0.9 | 2.9 ± 1.1 | 0.052 |

Groups are defined by sex-specific waist circumference thresholds (≥80 cm in females, ≥90 cm in males, applied uniformly across ages 10–21; see Section 2.7) and are the strata used in all analyses and figures reported in this manuscript. Continuous variables are mean ± SD and compared by the Mann–Whitney U test; categorical variables are n (%) and compared by the chi-square test, except for the current-smoker row, where the expected cell count is below five and Fisher’s exact test is reported. Of the 150 participants recruited, nine sequencing libraries were excluded for containing fewer than 1000 reads, giving the analytic sample of 141.
□ *Systolic ≥130 mmHg or diastolic ≥80 mmHg.* □ *Probing depth ≥4 mm on the Ramfjord index teeth.* □ *Self-reported current daily or occasional smoking.* □ *Mean of component questionnaire frequency items: Fast Food Score (fast food at lunch, at dinner, as a snack, as a late-night snack, and fried food); Processed Snack/Sweets Score (beef burgers, pizza, fried chicken, hot dogs, chips, donuts/cakes, chocolates, ice cream, frozen yogurt); Sugary Drinks Score (fizzy drinks, juices, chocolate milk). Higher scores indicate more frequent consumption.*
*DMFT, decayed, missing, and filled teeth; SD, standard deviation. Body mass index is not reported, as it was excluded from the analysis to avoid overadjustment on the adiposity construct that defines the outcome.*

### 2.8. Microbiome Preprocessing

Microbiome data were supplied as species-level read counts. A 10% prevalence filter was applied to reduce sparsity and noise, retaining taxa present in at least 10% of the cohort; this reduced the feature space from 417 to 214 taxa. Retained counts were log-transformed [log□□(count + 1 × 10□□)] and standardized to zero mean and unit variance. Counts were not converted to proportions for the primary analysis, because total sequencing depth did not differ between groups (median 107,882 versus 97,923 raw reads, p = 0.52) and the transformation is monotonic within each taxon. Because this is a preprocessing choice rather than a neutral step, the principal analyses were repeated under two alternative normalizations: total-sum scaling (proportional abundances) and the centered log-ratio transformation, the latter computed on the 214-taxon table with a pseudocount of 0.5. Results under both are reported in Section 3.4 and Table S7. No de-correlation filter was applied: every retained taxon was evaluated on equal footing in the regression analyses. Where read depth is described in the Results as a median of approximately 86,000, that figure refers to reads assigned to species-level taxa, which is lower than total raw sequencing depth.

### 2.9. Confounder Definition

A comprehensive set of demographics, clinical, and lifestyle variables was defined a priori to adjust for potential confounding. These included age, sex, diabetes status, elevated blood pressure (systolic ≥130 mmHg or diastolic ≥80 mmHg), periodontal disease status, and smoking status. Dietary habits were summarized into three composite scores, each the mean of its component questionnaire frequency items: a Fast Food Score (5 items: fast food eaten at lunch, at dinner, as a snack, as a late-night snack, and fried food), a Processed Snack/Sweets Score (9 items: beef burgers, pizza, fried chicken, hot dogs, chips, donuts and cakes, chocolates, ice cream, and frozen yogurt), and a Sugary Drinks Score (3 items: fizzy drinks, juices, and chocolate milk). Higher scores indicate more frequent consumption.

### 2.10. Statistical Analysis and Model Building

Group comparisons in Table 1 used the Mann–Whitney U test for continuous variables and the chi-square test for categorical variables, except for sparse rows with an expected cell count below five, for which Fisher’s exact test was used. The modeling analysis proceeded in six steps.

1. Univariate screening. Each standardized taxon was tested individually against central obesity using logistic regression, computing both raw *p*-values and Benjamini–Hochberg false discovery rate (FDR) q-values [30] (Table S1).
2. Firth bias-reduced estimation. Adjusted associations were estimated using Firth bias-reduced logistic regression [31], in which each taxon was modeled individually against the full covariate set (Table S2). This approach was adopted in preference to unpenalized stepwise selection because the combination of a large feature space, a modest event count, and sparse compositional data produces quasi-complete separation, under which maximum likelihood estimates diverge and are not interpretable [32]. Firth’s Jeffreys-prior penalty guarantees finite estimates and substantially reduces small-sample bias. Statistical significance was assessed by the penalized likelihood ratio test rather than the Wald test, because the Wald test applied to penalized estimates is known to be conservative [32]; in permutation checks on these data the Wald test rejected at 1.3% against a nominal 5%, whereas the penalized likelihood ratio test was adequately calibrated (Kolmogorov–Smirnov *p* = 0.25 against uniformity). For reference, an unpenalized forward stepwise model fit to the same data produced coefficients with standard errors on the log-odds scale as large as 2.31, whereas the corresponding Firth estimates had a maximum standard error of 0.82.
3. **Confounder sensitivity analysis.** The robustness of the leading taxa was assessed across three nested covariate sets: Minimal (sex, diabetes status), Behavioral (Minimal plus periodontal disease, smoking, and sport frequency), and Full (all covariates), with each taxon modeled individually within each set (Table S3).
4. **Correlated partners.** For each taxon in the leading panel, other taxa strongly correlated with it (Spearman |ρ| > 0.7 on relative abundance) were sought to characterize the co-abundant networks in which the signal might be embedded (Table S5).
5. **Prevalence and abundance decomposition.** Because species-level oral taxa are frequently absent from individual samples, the association for each nominally significant taxon was decomposed into two components. Detection prevalence, defined as the proportion of participants with a non-zero read count, was compared between groups using Fisher’s exact test. Relative abundance was then compared between groups using the Mann–Whitney U test, restricted to participants in whom the taxon was detected. This distinguishes an association driven by whether an organism is present from one driven by how abundant it is where present (Table S4).
6. Diversity analyses. Alpha diversity was summarized using the Shannon index, the Simpson index, observed richness, and Pielou’s evenness, each computed on proportional abundances and compared between groups by Mann–Whitney U test. Beta diversity was assessed using Bray–Curtis dissimilarities, tested by PERMANOVA [33] and visualized by principal coordinates analysis. PERMANOVA was run both unadjusted and with sex and diabetes status entered before central obesity status in a sequential (type I) design, using 9,999 permutations. Homogeneity of multivariate dispersion was tested by permutational analysis of multivariate dispersions (PERMDISP) [34] on distances to the group centroid in principal coordinate space. Diversity metrics were computed on the same 10%-prevalence-filtered 214-taxon table used throughout, so these results describe the common-taxon community rather than the full unfiltered feature space. Co-abundance structure among the nominally significant taxa was examined by hierarchical clustering of Spearman correlations using average linkage.

## 3. Results

### 3.1. Cohort Characteristics

Of the 150 participants recruited, 141 adolescents and young adults formed the primary analytic sample; 64 (45.4%) met the waist circumference criterion for central obesity and 77 (54.6%) did not. The two groups differed markedly in waist circumference (97.1 ± 15.3 cm vs. 75.6 ± 5.3 cm, *p* < 0.001), while age did not differ (16.5 ± 2.0 vs. 16.1 ± 2.4 years, *p* = 0.093). Females were over-represented in the central obesity group (71.9% vs. 44.2%, *p* = 0.002), consistent with the lower waist threshold applied to females. Systolic blood pressure was higher in the central obesity group (120.6 ± 10.0 vs. 113.7 ± 12.9 mmHg, *p* = 0.002), as was diastolic pressure (78.2 ± 9.0 vs. 75.8 ± 12.4 mmHg, *p* = 0.034), although the proportion meeting the elevated blood pressure threshold did not differ (50.0% vs. 42.9%, *p* = 0.498).

The cohort was recruited in part through diabetes clinics and is accordingly enriched for participants with diabetes, who comprised 44 (68.8%) of those with central obesity and 59 (76.6%) of those without (*p* = 0.391). Oral health measures were comparable between groups (periodontal disease 16.1% vs. 19.7%; DMFT 6.1 ± 4.8 vs. 5.7 ± 4.4). Among lifestyle variables, only daytime napping differed significantly (71.9% vs. 53.2%, *p* = 0.036); the three dietary composite scores, sport frequency, and smoking did not differ between groups, with sugary drink consumption marginally lower in the central obesity group (2.5 ± 0.9 vs. 2.9 ± 1.1, *p* = 0.052). Measured dietary and behavioral variables therefore did not differ materially between groups; however, non-significant comparisons do not establish the absence of confounding, and residual confounding from measurement error in the questionnaire instruments or from unmeasured dietary and behavioral factors cannot be excluded (Table 1).

### 3.2. Community Diversity

Community-level diversity did not differ between groups. Shannon diversity was marginally higher in participants with central obesity (2.89 vs. 2.76, *p* = 0.075), as was the Simpson index (0.867 vs. 0.850, *p* = 0.064), while observed richness (*p* = 0.282) and Pielou’s evenness (*p* = 0.286) showed no difference (Figure 1). Overall community composition was likewise similar: unadjusted PERMANOVA on Bray–Curtis dissimilarities gave pseudo-F = 1.17 with R² = 0.008 and *p* = 0.288, and adding sex and diabetes status to the model before central obesity left the result unchanged (R² = 0.006, pseudo-F = 0.82, *p* = 0.556; sex and diabetes status together accounted for R² = 0.042). Multivariate dispersion did not differ between groups (PERMDISP *p* = 0.747), so the null result is not an artifact of unequal within-group spread. Central obesity status therefore accounted for under 1% of the variation in community structure (Figure 2). Hierarchical clustering of Bray–Curtis distances did not resolve interpretable community types, producing a single dominant cluster and isolated singletons, and was therefore not pursued further. Any difference associated with central obesity in this cohort is therefore not a community-wide one among commonly carried taxa, which frames the taxon-level analyses that follow.

**Figure 1.**
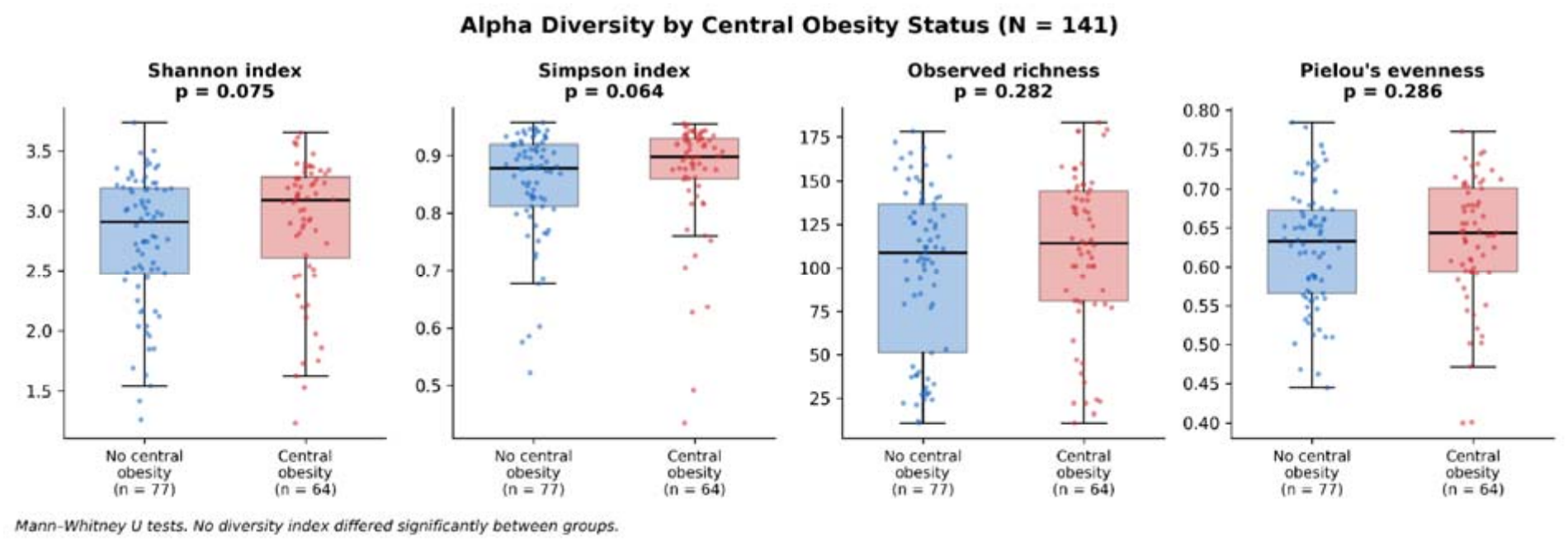
Alpha diversity by central obesity status (*N* = 141). Shannon index, Simpson index, observed richness, and Pielou’s evenness, each computed on proportional abundances of the 214 taxa retained after the 10% prevalence filter. Boxes show the median and interquartile range; points are individual participants. Groups were compared by Mann–Whitney U test; no index differed significantly.

**Figure 2.**
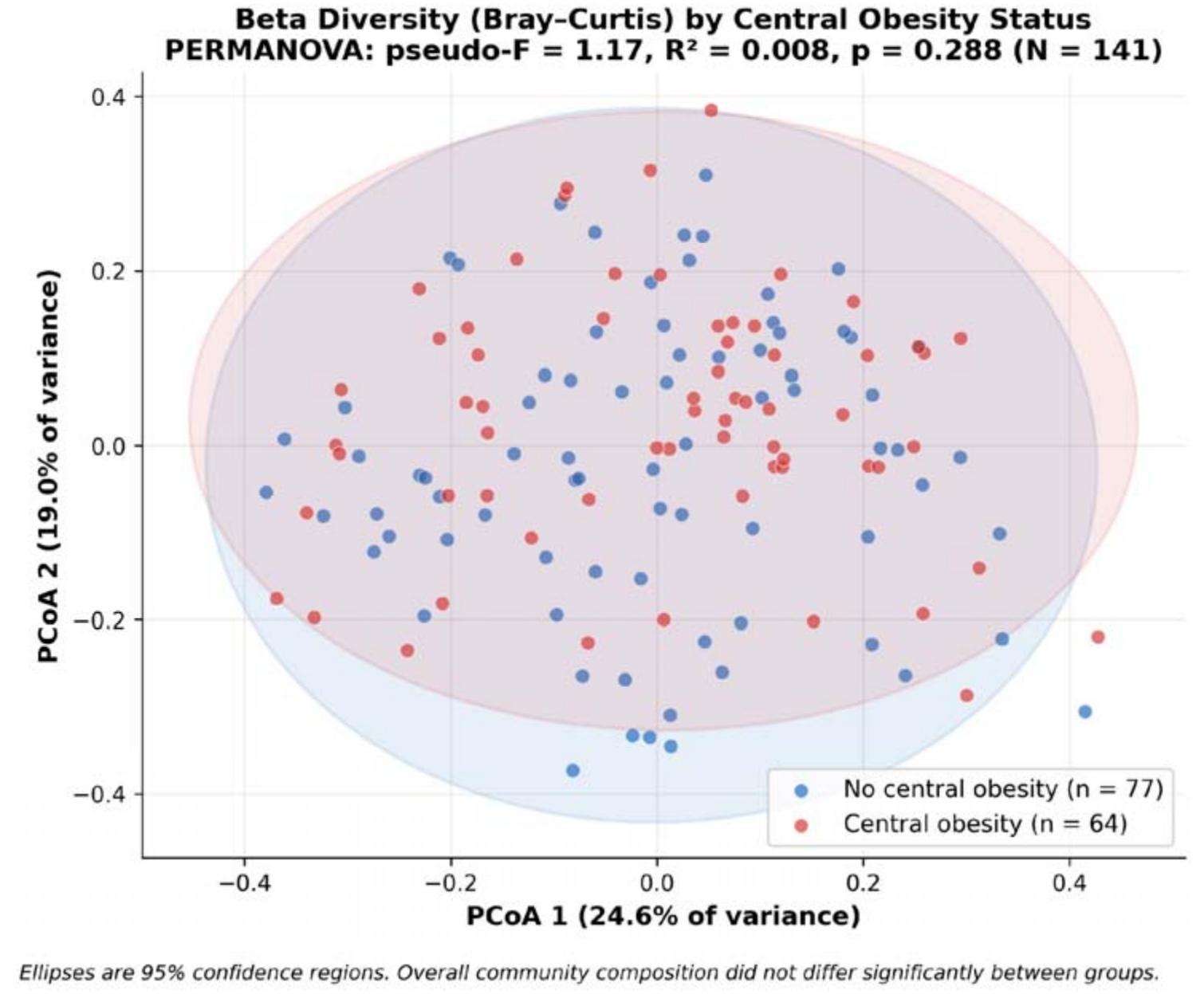
Beta diversity by central obesity status (N = 141). Principal coordinates analysis of Bray–Curtis dissimilarities computed on proportional abundances of the 214 taxa retained by the 10% prevalence filter. Ellipses are 95% confidence regions. Unadjusted PERMANOVA with 9,999 permutations gave pseudo-F = 1.17, R² = 0.008 and *p* = 0.288; with sex and diabetes status fitted first, R² = 0.006, pseudo-F = 0.82 and *p* = 0.556. PERMDISP *p* = 0.747.

### 3.3. Univariate Screening

In univariate logistic regression, 8 of the 214 taxa were nominally associated with central obesity at *p* < 0.05 (Figure S1; Table S1), and every one of the eight was positively associated: no taxon was less common or less abundant in participants with central obesity. The strongest univariate signals were *Streptococcus peroris* and *Prevotella oralis*, both of which persisted in the fully adjusted models reported below. As expected for a screen of this size, none of the univariate associations survived Benjamini–Hochberg correction, the minimum *q*-value being 0.68; the adjusted analysis that follows evaluates every retained taxon individually.

### 3.4. Adjusted Associations (Firth Bias-Reduced Regression)

In fully adjusted Firth models, seven of the 214 taxa showed positive nominal associations with central obesity. One of these was excluded from all subsequent analysis and interpretation. *Ralstonia pseudosolanacearum* (*p* = 0.048) is a soil-borne plant pathogen with no human oral habitat [35], and its profile in these data is that of reagent-derived DNA rather than of a colonizing organism: it was detected in 16 participants at a median of 8 reads and never above 45, it co-occurred almost perfectly with the soil bacterium *Bradyrhizobium* (15 of its 16 carriers, versus 4 of 125 non-carriers), and the samples carrying both fell in consecutive processing order, the signature of a shared extraction or amplification batch rather than of biology. *Ralstonia* is among the most frequently reported reagent and kit contaminants in low-biomass sequencing [36–38], and no extraction or no-template control libraries were sequenced in the parent project against which this could be tested directly. We report it here for completeness because it met the same statistical criterion as the others, but it is not treated as a biological finding, and the six taxa carried forward are as follows. The four leading by *p*-value were *Prevotella oralis* (OR 1.77 per 1-SD increase, 95% CI 1.17–2.65, *p* = 0.004), *Streptococcus peroris* (OR 1.58, 95% CI 1.07–2.32, *p* = 0.015), *Anaeroglobus geminatus* (OR 1.55, 95% CI 1.05–2.28, *p* = 0.020), and *Bifidobacterium dentium* (OR 1.49, 95% CI 1.01–2.21, *p* = 0.036); the remaining two were *Eggerthia catenaformis* (*p* = 0.039) and *Prevotella shahii* (*p* = 0.050). The 15 taxa with the smallest *p*-values are shown in Figure 3; all have odds ratios above 1, between approximately 1.4 and 1.8. Because these are adjusted associations on log-transformed abundances, a positive odds ratio does not by itself establish that a taxon is more abundant; the decomposition in Section 3.5 addresses this directly.

**Figure 3.**
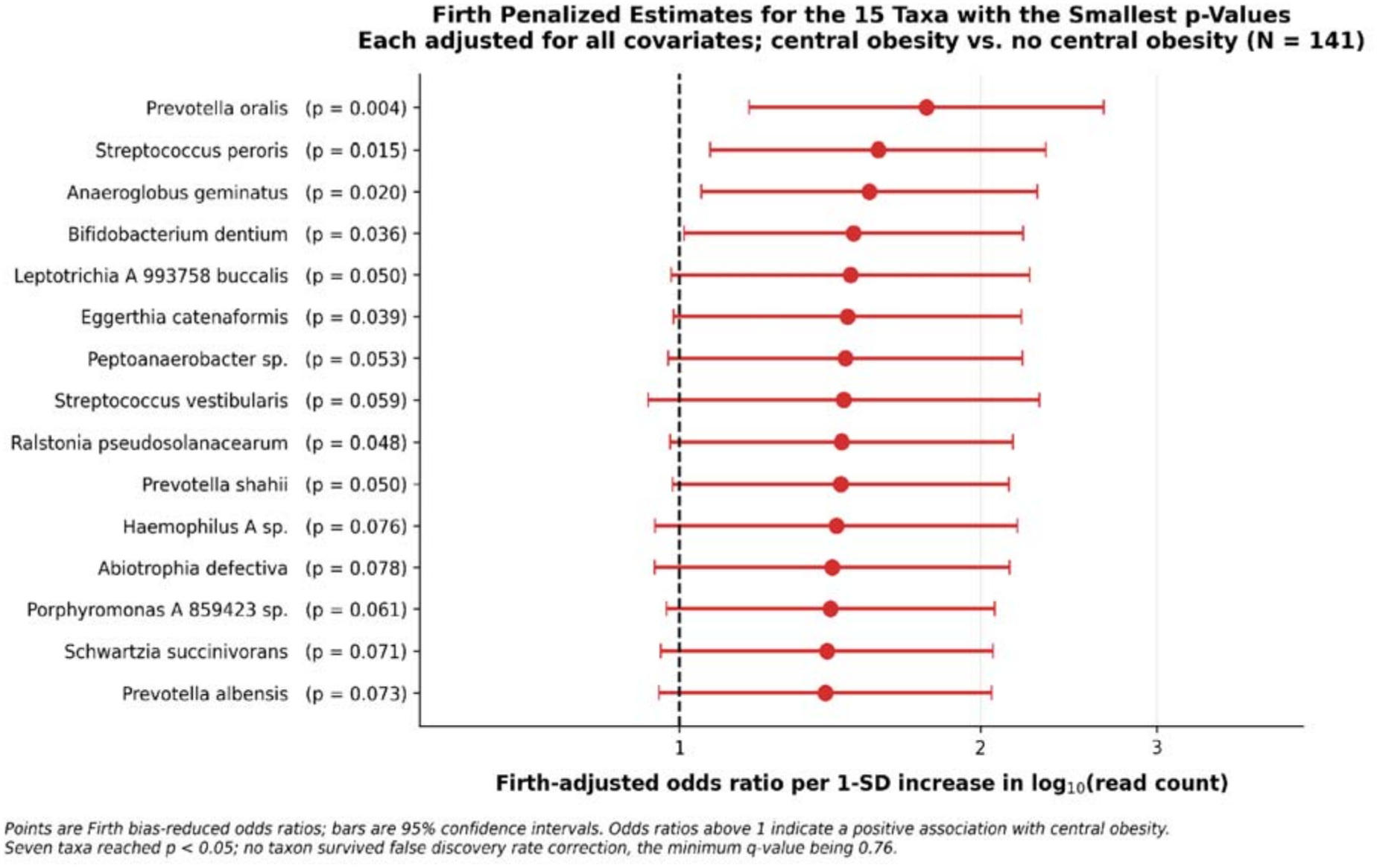
Firth bias-reduced adjusted odds ratios for the 15 taxa with the smallest *p*-values, each adjusted for the full covariate set, for central obesity versus no central obesity (waist circumference). Odds ratios are per 1-SD increase in log-transformed read count [log□□(count + 1 × 10□□), standardized within taxon], which is the quantity modelled; they are not per unit of relative abundance. These are the most strongly associated taxa, not a set of significant findings: only the uppermost taxa have confidence intervals excluding 1, and none survived false discovery rate correction. Horizontal bars are 95% confidence intervals and the dashed line marks an odds ratio of 1. Tick labels are plain odds ratios.

This yield should be judged against the null expectation. With 214 taxa tested, 10.7 would be expected to reach *p* < 0.05 by chance alone, so the number reaching that threshold falls within the range chance alone produces (the null range covering 95% of outcomes is 5 to 18 taxa), and no taxon survived Benjamini–Hochberg correction, the minimum *q*-value being approximately 0.76. The screen as a whole therefore provides no evidence of a cohort-wide microbial signature, and the individual associations reported above require confirmation in an independent sample before any can be regarded as established. *Prevotella oralis*, with the smallest *p*-value and the largest adjusted odds ratio, is the strongest such candidate.

The leading associations were also examined under an alternative outcome definition applying the Europid adult male threshold of ≥94 cm in place of ≥90 cm, which reclassifies three participants and yields 61 cases and 80 non-cases (Table S6). *Prevotella oralis* (*p* = 0.005), *Streptococcus peroris* (*p* = 0.012), *Anaeroglobus geminatus* (*p* = 0.028) and *Prevotella Shahii* (*p* = 0.042) remained nominally significant, while *Bifidobacterium dentium* (*p* = 0.083) and *Eggerthia catenaformis* (*p* = 0.102) did not. The three taxa with the smallest *p*-values under the primary definition are therefore robust to the choice of male threshold, whereas the two weakest are not; as with the primary analysis, no association survived correction for multiple testing under either definition.

The leading associations were also re-estimated under two alternative normalizations of the same 214-taxon table (Table S7). Under total-sum scaling the results are essentially unchanged: *Prevotella oralis* (OR 1.73, *p* = 0.005), *Streptococcus peroris* (1.64, *p* = 0.012), *Anaeroglobus geminatus* (1.55, *p* = 0.018) and *Eggerthia catenaformis* (1.47, *p* = 0.042) remain nominally significant. Under the centered log-ratio transformation, which treats the data as explicitly compositional, *P. oralis* remains positive and nominally significant (OR 1.52, 95% CI 1.01–2.28, *p* = 0.034) while the remaining six attenuate to non-significance (*p* = 0.08 to 0.75). *P. oralis* is therefore the one association that holds under every normalization examined, and the others should be read as dependent on the count-based specification.

The Firth estimates are substantially more stable than those obtained without penalization. An unpenalized forward stepwise model fit to the same data produced adjusted odds ratios spanning from 0.0019 to 1400, with standard errors on the log-odds scale up to 2.31, the signature of quasi-complete separation rather than of large underlying effects. The corresponding Firth estimates for the same taxa ranged from 0.05 to 22.2 with a maximum standard error of 0.82. Only the penalized estimates are reported as effect sizes.

### 3.5. Detection Prevalence and Abundance

Because most species-level taxa were absent from a majority of samples, the associations were decomposed into a detection component and an abundance component (Figure 4). Detection prevalence differed significantly between groups for four of the six taxa: *Prevotella oralis* was detected in 43.8% of participants with central obesity versus 22.1% of those without (*p* = 0.007), *Streptococcus peroris* in 45.3% versus 23.4% (*p* = 0.007), *Prevotella Shahii* in 43.8% versus 24.7% (*p* = 0.020), and *Anaeroglobus geminatus* in 40.6% versus 23.4% (*p* = 0.030). Each was therefore detected roughly twice as often in participants with central obesity.

**Figure 4.**
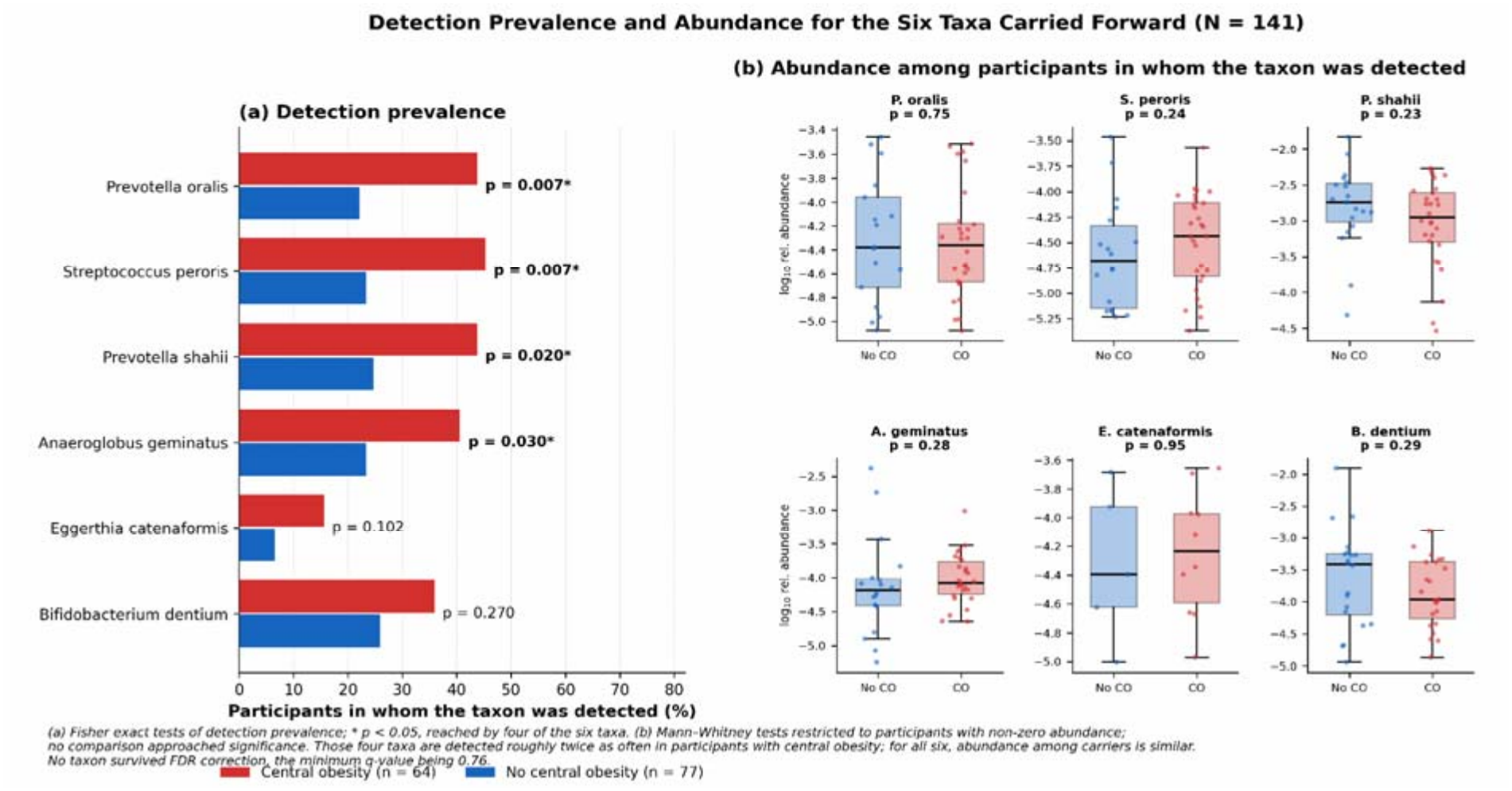
Decomposition of the associations for the six taxa carried forward from the adjusted Firth models. (a) Detection prevalence by group, tested by Fisher’s exact test; asterisks mark *p* < 0.05, which four of the six taxa reached. (b) Relative abundance restricted to participants in whom the taxon was detected, tested by Mann–Whitney U test; no comparison approached significance. The four taxa with significant prevalence differences are detected approximately twice as often in participants with central obesity but, where present, occur at similar relative abundance. No taxon survived false discovery rate correction.

It should be noted that this set of four is not the same as the four leading taxa by regression *p*-value reported in Section 3.4. Three taxa appear in both: *Prevotella oralis*, *Streptococcus peroris*, and *Anaeroglobus geminatus*. *Bifidobacterium dentium* ranks fourth by adjusted odds ratio but its detection prevalence did not differ significantly between groups (*p* = 0.270), whereas *Prevotella Shahii* ranks last of the six in the regression yet shows one of the clearest prevalence differences. The two analyses therefore rank the same six taxa differently, and neither ordering should be read as a definitive ranking of importance.

By contrast, among participants in whom a taxon was detected, relative abundance did not differ between groups for any of the six taxa (*p* = 0.23 to 0.95). The association is thus compatible with a difference in whether these organisms were detected rather than in how abundant they were once detected, a distinction that the log-transformed regression models could not separate. These comparisons are unadjusted and were applied to taxa selected on the same outcome data, so they characterize the observed difference rather than confirm it independently. All six are minor community members, detected in 11% to 33% of participants and, among carriers, typically accounting for well under 0.2% of reads. Read support for detection varied considerably: against a median of approximately 86,000 reads assigned to species-level taxa per sample, the median count among carriers ranged from 3 reads (*Streptococcus Peroris*) to 171 reads (*Prevotella shahii*), and for three of the six most carriers were identified on ten reads or fewer. Per-taxon detection counts are given in Table S4.

### 3.6. Confounder Sensitivity

Across the three nested covariate sets, the leading associations were largely insensitive to adjustment specification (Figure 5). *Prevotella oralis*, *Streptococcus peroris*, and *Anaeroglobus geminatus* remained nominally significant (p ≤ 0.043 in every set; Table S3) under Minimal, Behavioral, and Full adjustment alike, indicating that these associations are not artifacts of any particular covariate configuration. The stability of the estimates across adjustment sets contrasts with the instability observed under unpenalized estimation and supports the use of penalized methods in cohorts of this size.

**Figure 5.**
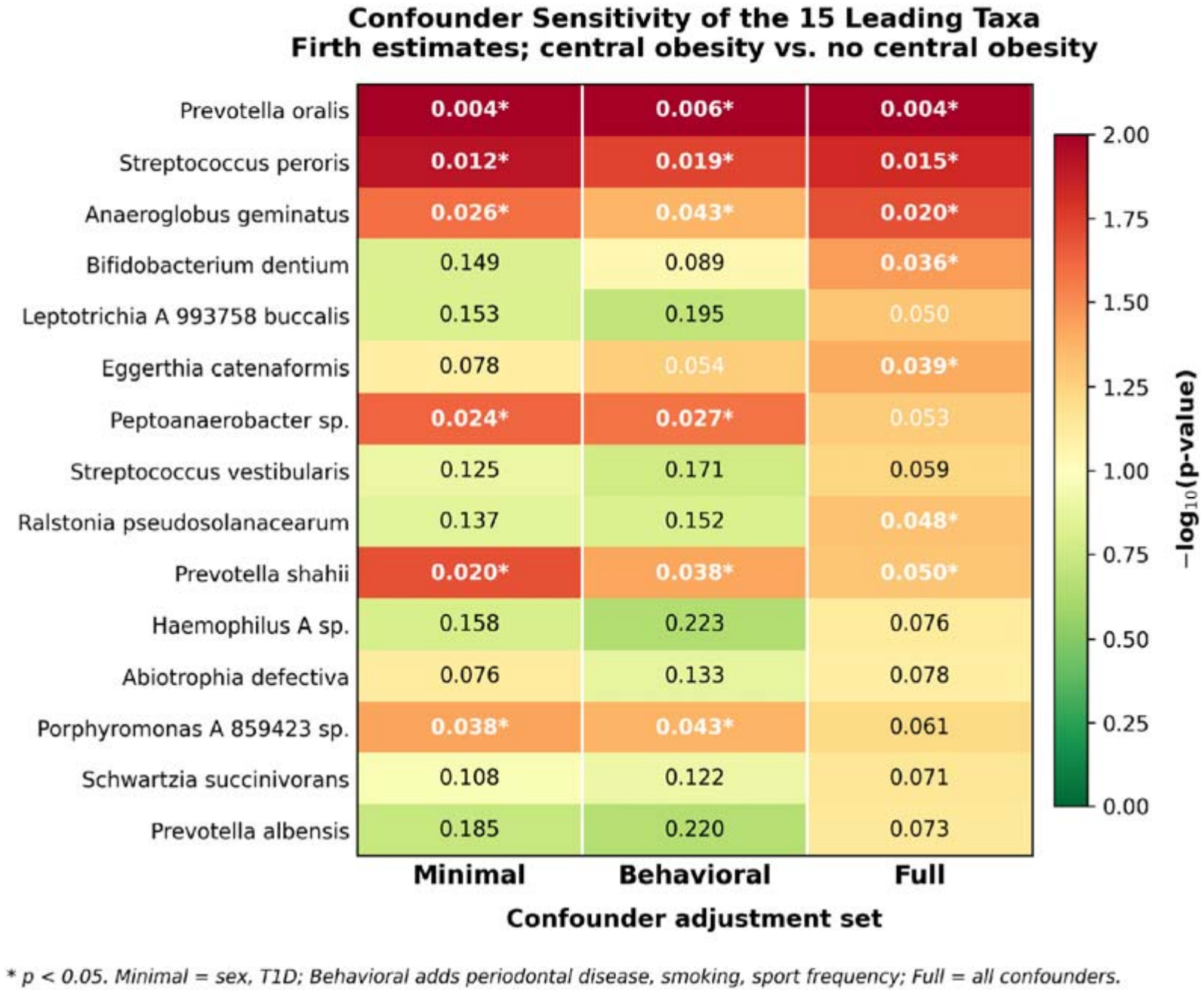
Confounder sensitivity of the 15 leading taxa across Minimal (sex, diabetes status), Behavioral (Minimal plus periodontal disease, smoking, sport frequency), and Full (all covariates) adjustment sets. Cell values are Firth *p*-values; color reflects −log (*p*-value) and asterisks mark *p* < 0.05.

### 3.7. Correlated Microbial Networks

Network analysis found no taxon outside the six carried forward that was highly correlated with any of them (Spearman |ρ| > 0.7); the strongest correlation was ρ = 0.62, between *Prevotella Shahii* and *Oribacterium* sp. (Table S5). Among the six taxa carried forward, pairwise co-abundance correlations were themselves modest (median Spearman ρ = 0.18, maximum 0.40), indicating that these organisms do not form a tightly co-occurring consortium (Figure S2). Because correlated taxa can substitute for one another, the identity of any single taxon should nevertheless be interpreted with caution.

## 4. Discussion

This study set out to determine whether the oral microbiome carries information about central obesity in adolescents and young adults, and it identifies specific candidate organisms that do. In a cohort of Kuwaiti participants, six of 214 salivary taxa were carried forward as positively associated with waist-circumference–defined central obesity after adjustment for eleven demographic, clinical, and dietary covariates, in the same direction as the taxon-level differences reported in other adolescent cohorts [6,12–14]. Three of these, *Prevotella oralis, Streptococcus peroris, and Anaeroglobus geminatus*, proved robust to every analytical choice we varied: they remained nominally significant whether the adjusted model contained two covariates or eleven, and they remained associated when the outcome definition itself was changed to the Europid adult male threshold. *P. oralis* held in addition under the compositional (centered log-ratio) specification, which is the most conservative normalization we applied. Two of them, *S. peroris* and *A. geminatus*, were also the most stable taxa in a preliminary analysis of this cohort that used unpenalized selection and a slightly larger sample; because that analysis draws on the same participants this is evidence of stability across analytical approaches rather than independent replication.

Every one of the identified taxa was associated with central obesity in the positive direction. The identities of these organisms converge on a coherent theme: with one exception, they are acid-producing fermenters of dietary carbohydrate. *Prevotella oralis* is a moderately saccharolytic anaerobe of saliva and dental plaque [39], and *Prevotella Shahii* is a non-pigmented obligate anaerobe of the normal oral microbiota [40]. *Streptococcus Peroris* belongs to the mitis group of early colonizers that generate acid from dietary sugars [41]. *Bifidobacterium dentium* ferments sugars through the bifid shunt, is strongly acidogenic even at low pH, is unusually fluoride-tolerant, and is repeatedly recovered from carious lesions [42]. *Eggerthia catenaformis*, formerly *Lactobacillus catenaformis*, is an anaerobic rod reported as an opportunistic pathogen of odontogenic origin [43]. An oral environment with greater fermentable carbohydrate availability and a correspondingly lower pH would favor precisely this set of organisms, and that is the hypothesis these taxa most directly generate. *Anaeroglobus geminatus*, a Veillonellaceae coccus reported chiefly in association with periodontal inflammation [44,45], is the exception and may mark a different process. We are explicit that the present data do not by themselves demonstrate this mechanism: the dietary composite scores did not differ between groups, and DMFT and periodontal disease status were comparable, so testing it will require direct measurement of salivary pH, buffering capacity, and carbohydrate exposure. What these data do establish is which organisms such a study should measure.

The most interpretable finding of this study emerged not from the regression coefficients but from decomposing them. Among the six taxa carried forward, four showed notable different detection prevalence between groups: *Prevotella oralis, Streptococcus peroris, Prevotella Shahii, and Anaeroglobus geminatus* were each detected in roughly twice as many participants with central obesity as without. For none of the six did relative abundance differ among carriers. This is a different statement from the one the odds ratios alone convey. It indicates that what differs between these groups is whether particular organisms were detected above the achieved sequencing limit, rather than the degree to which they had expanded where they were detected. Detection above a sequencing threshold is not equivalent to biological colonization, and the data cannot distinguish true absence from abundance below the limit of detection. With that caveat, a difference in detection rather than in abundance would be consistent with an altered oral environment permitting a wider set of taxa to establish or persist at detectable levels, a process plausibly governed by local pH, salivary flow, dietary substrate availability, and competition at the point of establishment, rather than with selective expansion of a few organisms. Because detection also depends on sequencing depth, this interpretation requires that depth be comparable between groups, which it was (p = 0.52). It also requires caution about ranking: the prevalence analysis and the regression order the same six taxa differently, and neither ordering is definitive at this sample size.

The diversity results sharpen this finding rather than weakening it. Neither alpha diversity nor overall community composition differed between groups, with central obesity accounting for under 1% of the variation in Bray–Curtis dissimilarity, and the result was unchanged after adjustment for sex and diabetes status and not attributable to unequal within-group dispersion. The difference associated with central adiposity in this cohort is therefore not a diffuse, community-wide shift but a localized one, carried by a small number of identifiable organisms. That is a more specific and more tractable claim than a dysbiosis signature, and it is consistent with reports that oral microbiome differences in metabolic phenotypes are taxon-specific rather than wholesale [10,11].

Several biologically plausible routes could connect the oral microbiome to adiposity, and they are not mutually exclusive. The most direct is anatomical. Saliva delivers on the order of 10¹¹ bacteria to the gastrointestinal tract each day, and strain-resolved analysis of paired saliva and stool samples shows that oral organisms are transmitted along the gastrointestinal tract and can persist distally, more extensively in disease states than in health [19]. In gnotobiotic models, oral strains that establish ectopically in the intestine induce inflammatory T helper 1 cell responses [18], providing a mechanism by which an altered oral community could contribute to the low-grade systemic inflammation that accompanies central adiposity. This pathway is contested: in healthy adults, paired oral and fecal amplicon profiles overlap very little, arguing that substantial oral-to-gut colonization is not a normal feature of health [20]. If the pathway operates at all, it may therefore require a permissive gut environment.

A second route is metabolic and does not require the organisms to leave the mouth. Oral bacteria on the tongue dorsum reduce dietary nitrate to nitrite, which is converted to nitric oxide and contributes to vascular and metabolic regulation; in a diabetes-free adult cohort, a higher relative abundance of nitrate-reducing oral bacteria was associated with lower insulin resistance [16]. A parallel route runs through inflammation: periodontal infection and insulin resistance have a well-documented bidirectional relationship [17], and oral microbial composition has been associated with prevalent and incident type 2 diabetes in adults [21,22]. The taxa identified here also bear on substrate metabolism: *Prevotella oralis* and *Prevotella Shahii* are saccharolytic anaerobes, and in the gut the genus *Prevotella* has been linked to fermentation of dietary fiber and improved glucose handling [15], so the direction of any metabolic contribution is not obvious a priori and may depend on the substrate available in each niche.

A third possibility is behavioral rather than metabolic, and it reverses the usual direction of reasoning. Alterations in the oral microbiota have been associated with modified gustatory and retronasal olfactory perception and, consequently, with dietary preference [12,46,47], providing a pathway whereby oral community structure could influence adiposity without any direct metabolic effect. The converse is equally plausible and cannot be excluded by a cross-sectional design: the extent to which these associations are modified by ethnicity and habitual diet remains incompletely characterized [48], and in animal models a high-fat diet reshapes salivary and gut communities in distinguishable ways, indicating that diet can drive oral community structure rather than only follow it [49]. None of the measured dietary variables differed significantly between the two groups in this cohort. That absence of difference does not establish that diet is not a confounder, since the questionnaire instruments are subject to measurement error and the comparisons had limited power; it establishes only that the microbial differences are not explained by the dietary variables as measured here. Comparative analyses have reported that salivary composition tracks adiposity measures with fidelity comparable to fecal composition in some populations [7,8], which is relevant given the substantially lower participant burden of saliva collection.

These considerations also carry a translational rationale. Interventions that deliberately modify the gut microbiome, including probiotic supplementation and fecal microbiota transplantation (FMT), have been shown to influence metabolic health. Transfer of intestinal microbiota from lean donors improved insulin sensitivity in individuals with metabolic syndrome [58], and the metabolic features of obesity can themselves be transmitted through the microbiota, as shown by colonizing germ-free mice with gut communities from twins discordant for obesity [55]. In people with obesity, oral-capsule FMT was safe and altered the gut microbiome, although it did not by itself reduce body mass index [59], and meta-analysis of randomized trials indicates that probiotics produce small but statistically significant reductions in body weight, body mass index and fat mass [60]. Taken together, these studies show that the microbiome is a modifiable component of metabolic disease, although effects in humans are modest and variable. Any such approach depends on knowing which organisms matter, and identifying them is the first step. The gut, however, is difficult to sample repeatedly, particularly in children and adolescents, whereas saliva can be collected within minutes without clinical infrastructure. If oral taxa such as those identified here are confirmed in longitudinal studies, saliva could provide a simple, noninvasive and cost-effective means of screening, of monitoring microbial change during interventions, and of testing whether oral or gut-directed approaches influence the oral community.

Table 2 sets the six taxa against the published literature, together with the direction and strength of the association observed here. Three points follow from that comparison. First, the direction we observe is the direction the adolescent literature reports: *Prevotella* and *Veillonella* rise with body mass index in adolescent saliva [13,14], *Veillonella* species are elevated in adolescent obesity [6], and oral *Prevotella*, *Streptococcus* and *Veillonella* species correlate with waist circumference specifically in adults [50]. Second, one of our taxa has direct species-level corroboration: *Bifidobacterium dentium* was enriched in the saliva of people with obesity in an independent human cohort [8], making it the one candidate here whose identity, body site and direction have all been reported before. For *Prevotella oralis, Prevotella Shahii* and *Anaeroglobus geminatus* the supporting evidence is at genus or family level, and for *Streptococcus peroris* and *Eggerthia catenaformis* there is no species-level evidence yet, which is a statement about how little these organisms have been studied rather than about the strength of the present association. Third, the literature is not uniformly concordant: a saliva study of central obesity in children reported several oral *Prevotella* species to be absent rather than enriched in the central obesity group [51], and mitis-group streptococci closely related to *S. peroris* were depleted rather than enriched in the saliva of adults with obesity [8]. We note these discordances rather than setting them aside, because they bear directly on which candidates are worth pursuing. The pattern that emerges across this literature is not convergence on a single set of obesity-associated organisms, but the repeated recurrence of saccharolytic, acid-producing members of the oral community, *Prevotella, Veillonella, Streptococcus,* oral *Bifidobacterium*, with varying species-level identity, which is what would be expected if the shared driver is the fermentable carbohydrate available in the mouth rather than any one organism.

**Table 2.**
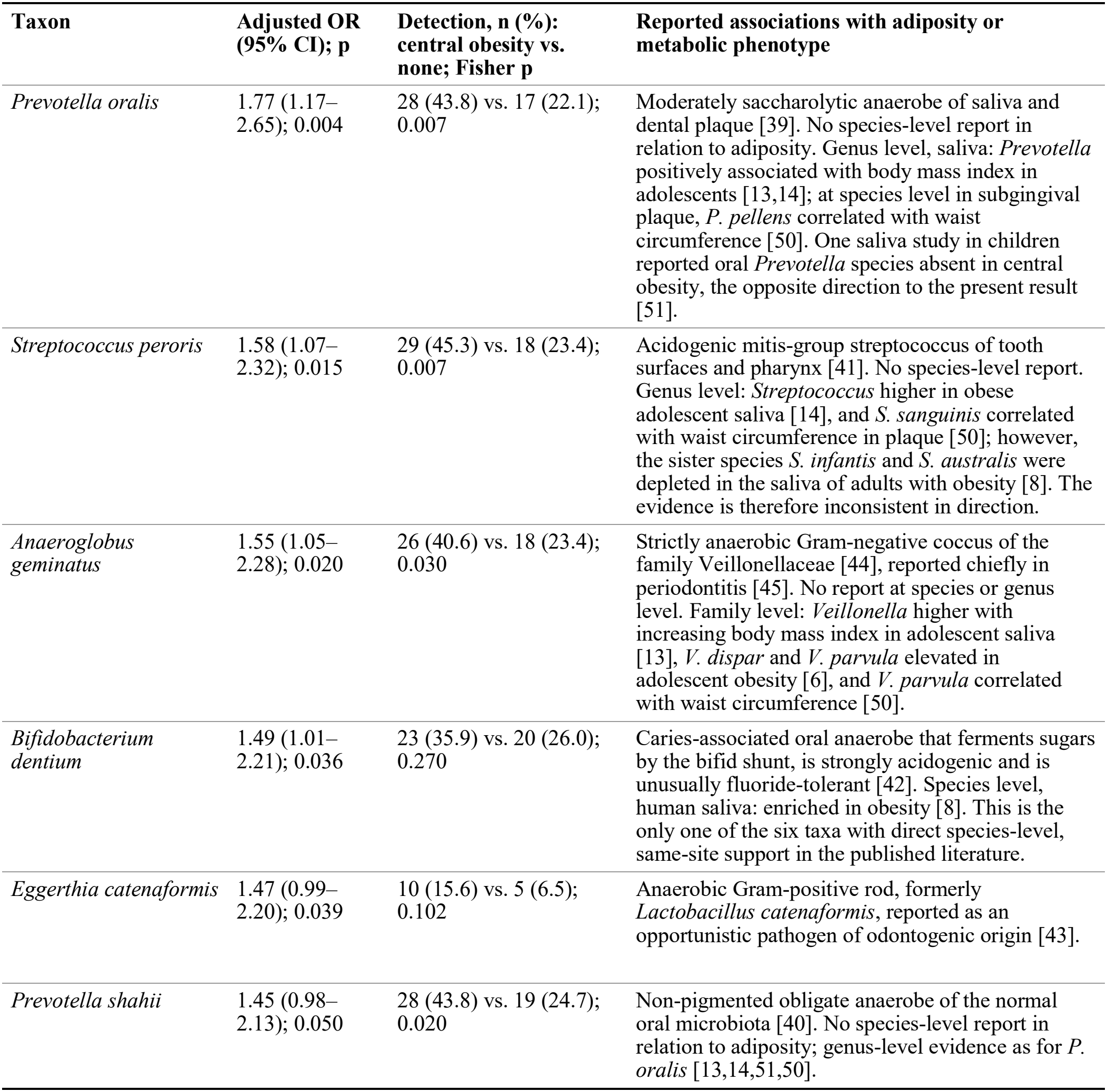
The six taxa carried forward from the adjusted Firth models, shown with the association observed in this cohort and with previously reported associations between each taxon, its genus or its family and adiposity or metabolic phenotype. Odds ratios are Firth bias-reduced estimates per 1-SD increase in log-transformed read count, adjusted for the full covariate set; p-values are from the penalized likelihood ratio test and are nominal, as no taxon survived false discovery rate correction. Detection is the number and percentage of participants in whom the taxon was observed above the achieved sequencing threshold, compared by Fisher’s exact test. Median reads in carriers are given against a median of approximately 86,000 reads assigned to species-level taxa per sample. Literature is labelled by the taxonomic level at which the evidence exists; where no report was identified, this is stated.

| **Taxon** | **Adjusted OR (95% CI); p** | **Detection, n (%): central obesity vs. none; Fisher p** | **Reported associations with adiposity or metabolic phenotype** |
|---|---|---|---|
| *Prevotella oralis* | 1.77 (1.17–2.65); 0.004 | 28 (43.8) vs. 17 (22.1); 0.007 | Moderately saccharolytic anaerobe of saliva and dental plaque [39]. No species-level report in relation to adiposity. Genus level, saliva: *Prevotella* positively associated with body mass index in adolescents [13,14]; at species level in subgingival plaque, *P. pellens* correlated with waist circumference [50]. One saliva study in children reported oral *Prevotella* species absent in central obesity, the opposite direction to the present result [51]. |
| *Streptococcus peroris* | 1.58 (1.07–2.32); 0.015 | 29 (45.3) vs. 18 (23.4); 0.007 | Acidogenic mitis-group streptococcus of tooth surfaces and pharynx [41]. No species-level report. Genus level: *Streptococcus* higher in obese adolescent saliva [14], and *S. sanguinis* correlated with waist circumference in plaque [50]; however, the sister species *S. infantis* and *S. australis* were depleted in the saliva of adults with obesity [8]. The evidence is therefore inconsistent in direction. |
| *Anaeroglobus geminatus* | 1.55 (1.05–2.28); 0.020 | 26 (40.6) vs. 18 (23.4); 0.030 | Strictly anaerobic Gram-negative coccus of the family Veillonellaceae [44], reported chiefly in periodontitis [45]. No report at species or genus level. Family level: *Veillonella* higher with increasing body mass index in adolescent saliva [13], *V. dispar* and *V. parvula* elevated in adolescent obesity [6], and *V. parvula* correlated with waist circumference [50]. |
| *Bifidobacterium dentium* | 1.49 (1.01–2.21); 0.036 | 23 (35.9) vs. 20 (26.0); 0.270 | Caries-associated oral anaerobe that ferments sugars by the bifid shunt, is strongly acidogenic and is unusually fluoride-tolerant [42]. Species level, human saliva: enriched in obesity [8]. This is the only one of the six taxa with direct species-level, same-site support in the published literature. |
| *Eggerthia catenaformis* | 1.47 (0.99–2.20); 0.039 | 10 (15.6) vs. 5 (6.5); 0.102 | Anaerobic Gram-positive rod, formerly *Lactobacillus catenaformis*, reported as an opportunistic pathogen of odontogenic origin [43]. |
| *Prevotella shahii* | 1.45 (0.98–2.13); 0.050 | 28 (43.8) vs. 19 (24.7); 0.020 | Non-pigmented obligate anaerobe of the normal oral microbiota [40]. No species-level report in relation to adiposity; genus-level evidence as for *P. oralis* [13,14,51,50]. |

### 4.2. Limitations and Future Directions

Several limitations qualify these findings. First, the cross-sectional design precludes inference about temporality or causality: it cannot be determined whether the observed microbial differences precede the development of central obesity or reflect its dietary and metabolic consequences. Second, the study is underpowered for the number of features tested. With 64 events and 214 candidate taxa, no individual association survived false discovery rate correction, and the analysis should be regarded as a screening exercise rather than a confirmatory one.

The definition of the outcome is a further limitation. The sex-specific waist circumference thresholds applied here (≥80 cm in females, ≥90 cm in males, across ages 10–21) follow the parent cohort study rather than the IDF pediatric algorithm. The two approaches classify this cohort identically except for the male threshold (Section 2.7); the three leading taxa were robust to that choice, whereas two weaker associations were not (Table S6). No waist circumference percentile reference from a Kuwaiti or Gulf pediatric population was available.

## 5. Conclusions

This study identified six salivary bacterial taxa associated with central obesity in adolescents and young adults in Kuwait, with *Prevotella oralis*, *Streptococcus Peroris* and *Anaeroglobus geminatus* showing the most consistent associations. The signal was carried by specific organisms rather than by a shift in the overall oral community, and all six taxa were more commonly detected in participants with central obesity. Because the study was cross-sectional and no individual association survived correction for multiple testing, these findings are hypothesis-generating rather than confirmatory.

Saliva is a convenient sample to study: it is simple and noninvasive to collect and more cost effective than gut microbiome sampling. Interventions that modify the gut microbiome, such as probiotics and fecal microbiota transplantation, have shown that the microbiome can be altered to improve metabolic health. Once obesity-associated oral taxa are confirmed in larger, longitudinal studies, they may guide future studies and interventions, and saliva offers a practical way to carry these out in adolescents.

## Abbreviations

16S rRNA: 16S ribosomal RNA
ASV: Amplicon sequence variant
BMI: Body mass index
CI: Confidence interval
DBP: Diastolic blood pressure
DMFT: Decayed, missing, and filled teeth
FDR: False discovery rate
IDF: International Diabetes Federation
OR: Odds ratio
PERMANOVA: Permutational multivariate analysis of variance
PERMDISP: Permutational analysis of multivariate dispersions
OTU: Operational taxonomic unit
SBP: Systolic blood pressure
SD: Standard deviation
Diabetes status: Diabetes status (presence of diabetes)
VIF: Variance inflation factor
WHO: World Health Organization

## Declarations

### Institutional Review Board Statement

The study was conducted in accordance with the Declaration of Helsinki and approved by the Kuwait Ministry of Health, the Dasman Diabetes Institute Office of Regulatory Affairs, and Tufts University. The studies were conducted in accordance with local legislation and institutional requirements.

### Informed Consent Statement

The studies involving humans were approved by Dasman Diabetes Institute Office of Regulatory Affairs & Tufts University. The studies were conducted in accordance with the local legislation and institutional requirements. Written informed consent for participation in this study was provided by the participants’ legal guardians/next of kin.

### Data Availability Statement

The datasets presented in this study can be found in online repositories. The names of the repository/repositories and accession number(s) can be at: https://www.ncbi.nlm.nih.gov/, PRJNA1347426.

### Author Contributions

RM: Validation, Investigation, Data curation, Writing – review & editing. ABA: Writing – original draft. ZBA: Writing – original draft, Visualization, Writing – review & editing. FA: Writing – original draft, Writing – review & editing. SAHSHA: Writing – original draft, Writing – review & editing. DAHA: Writing – original draft, Writing – review & editing. ANA: Writing – original draft. RI: microbiome analysis-lab work,methodology and software MM:informatics - data analysis methodology AR: Writing - drafting - resources. RM and ABA contributed equally to this work. All authors have read and agreed to the published version of the manuscript.

## Acknowledgments

We sincerely thank all participants for their involvement in this study, without whom this work would not have been possible. We extend special gratitude to our dedicated research team for their contributions to data collection, particularly our research coordinator, Tahreer H. Alshammari, and the following dentists for their invaluable expertise: Mohammad S. Mohammad, Asma Nasher Alharbi, Hajar Nasher Alharbi, Ali Abdulhadi Boabbas, Mohammed Ben Eid, Abdullah Mahmoud Alawady, Ward Bouresly, Bader M. Albassam, Khaled F. Albusairi, Husain Shaker Ejbara, Duaa Farhan Alshammari, Haia Adel Alabbasi, Fatmah Salmeen Johar, Hamad Abdulaziz Aldhubaiei, Abdullah Ishaq Alkandari, Abdulaziz Yousef Alkandari, Mike Zhang, and Sulaiman Alonaizi. Special thanks to Salma A El-kattan for reviewing and editing. We also extend special recognition to Muawia Qudaimat and Muneera BoRashed for providing training and calibration for the oral examination protocols.

