## supplementary materials for "Salivary Bacterial Signatures of Central Obesity in Adolescents"

*Salivary Microbial Associations with Central Obesity in Adolescents*

All supplementary analyses use the primary analytic sample of 141 participants (64 with central obesity, 77 without; 150 recruited, 9 sequencing libraries with fewer than 1,000 reads excluded). Central obesity was defined by sex-specific waist circumference (≥80 cm in females, ≥90 cm in males). Odds ratios are per 1-SD increase in log-transformed read count [log₁₀(count + 1 × 10⁻⁶), standardized within taxon] unless stated otherwise. Taxon names follow the GTDB-style labels used in the sequencing output. All tables derive from the locked analysis dataset (Central_Obesity_Analysis_Dataset_N141.xlsx).

### Supplementary Figures

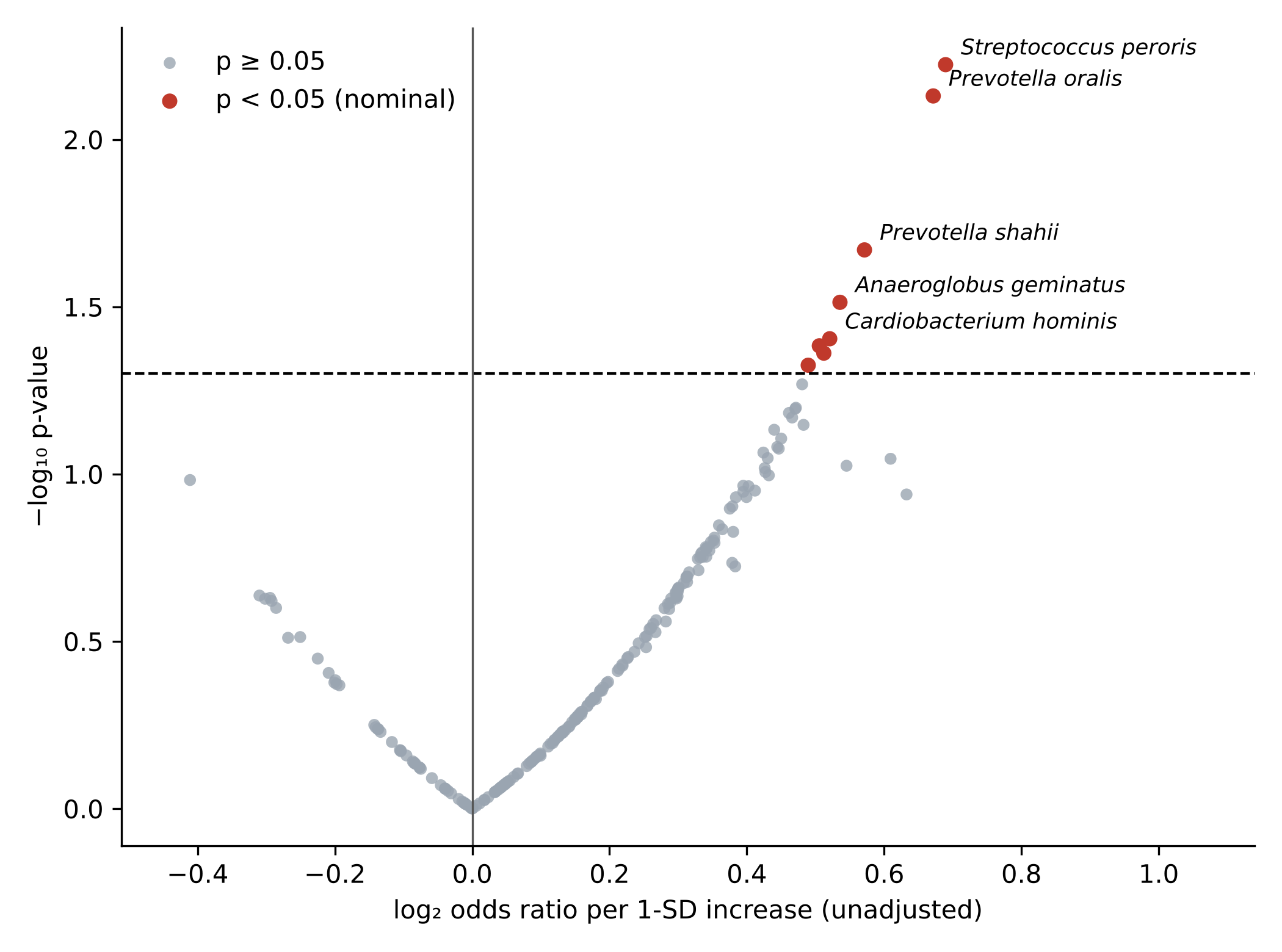

**Figure S1.** Volcano plot of univariate (unadjusted) associations between oral microbiome taxa and central obesity (N = 141). Each point is one of the 214 taxa retained after the 10% prevalence filter; the dashed line marks p = 0.05. Eight taxa reached nominal significance, all with a positive association, and the five with the smallest p-values are labelled. None survived Benjamini–Hochberg correction (minimum q = 0.68). These unadjusted results are superseded by the covariate-adjusted Firth estimates in Section 3.4 of the main text.

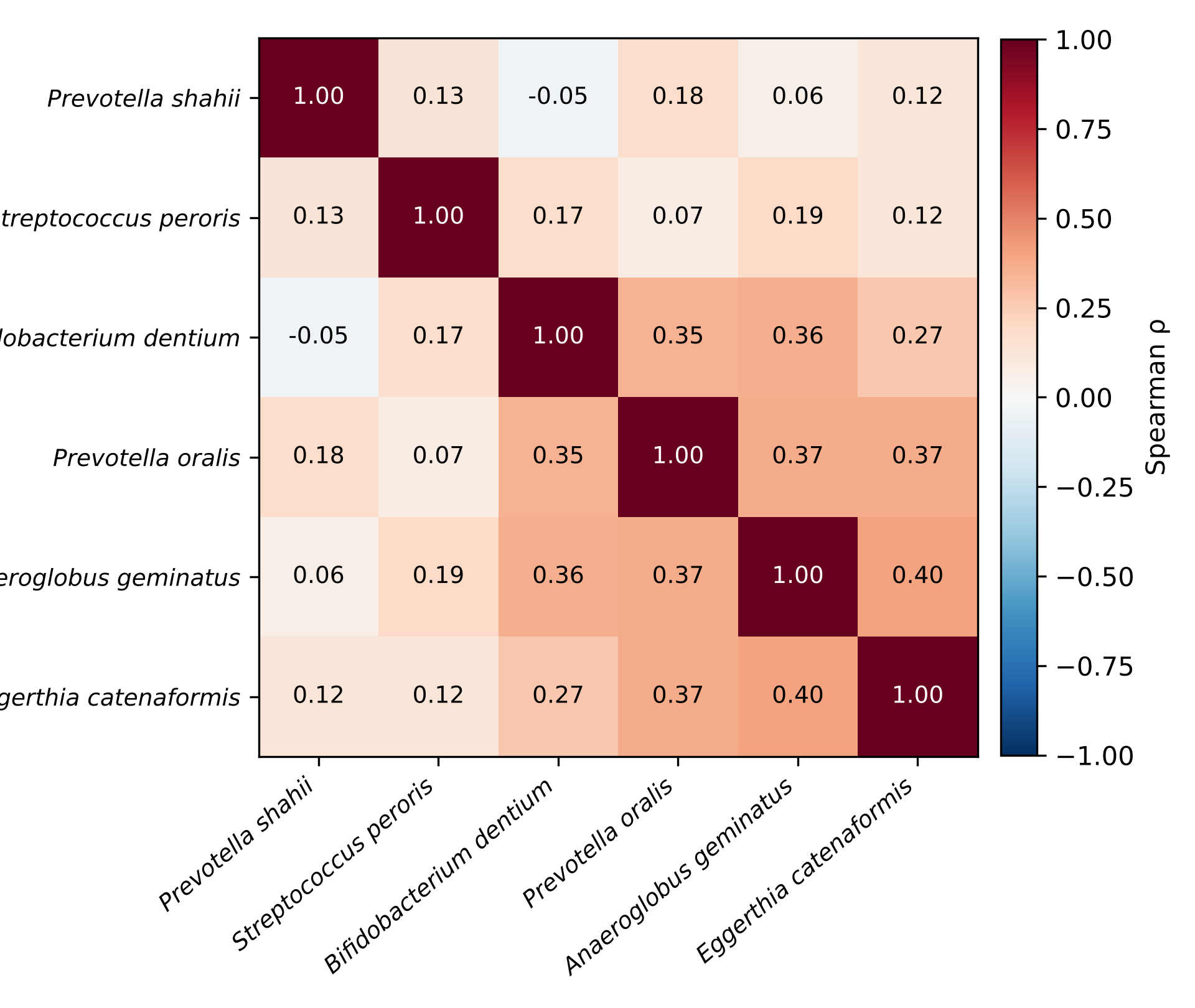

**Figure S2.** Co-abundance of the six taxa carried forward from the adjusted Firth models (N = 141). Cells are pairwise Spearman correlations of relative abundance; rows and columns are ordered by hierarchical clustering (average linkage on 1 − ρ). Correlations are modest (median ρ = 0.18, maximum ρ = 0.40), indicating that these taxa do not form a tightly co-occurring consortium.

### Supplementary Tables

**Table S1.** Unadjusted logistic regression of central obesity on each of the 214 taxa retained after the 10% prevalence filter, ordered by p-value. Odds ratios per 1-SD increase; 95% Wald confidence intervals; q = Benjamini–Hochberg false discovery rate.

| **Taxon** | **OR** | **95% CI** | **p** | **q (BH)** | **Direction** |
| --- | --- | --- | --- | --- | --- |
| *Streptococcus peroris* | 1.61 | 1.15–2.27 | 0.006 | 0.677 | Higher in central obesity |
| *Prevotella oralis* | 1.59 | 1.13–2.24 | 0.007 | 0.677 | Higher in central obesity |
| *Prevotella shahii* | 1.49 | 1.06–2.08 | 0.021 | 0.677 | Higher in central obesity |
| *Anaeroglobus geminatus* | 1.45 | 1.04–2.03 | 0.031 | 0.677 | Higher in central obesity |
| *Cardiobacterium hominis* | 1.43 | 1.02–2.02 | 0.039 | 0.677 | Higher in central obesity |
| *Neisseria oralis* | 1.42 | 1.01–1.99 | 0.041 | 0.677 | Higher in central obesity |
| *Eubacterium B sulci* | 1.43 | 1.01–2.01 | 0.044 | 0.677 | Higher in central obesity |
| *Porphyromonas A 859423 sp.* | 1.40 | 1.00–1.96 | 0.047 | 0.677 | Higher in central obesity |
| *Neisseria elongata* | 1.40 | 0.99–1.96 | 0.054 | 0.677 | Higher in central obesity |
| *Campylobacter A showae* | 1.39 | 0.98–1.96 | 0.063 | 0.677 | Higher in central obesity |
| *Alloprevotella rava* | 1.39 | 0.98–1.96 | 0.064 | 0.677 | Higher in central obesity |
| *GCA-2749205 sp.* | 1.38 | 0.98–1.94 | 0.066 | 0.677 | Higher in central obesity |
| *Oribacterium sp.* | 1.38 | 0.98–1.95 | 0.068 | 0.677 | Higher in central obesity |
| *Capnocytophaga gingivalis* | 1.40 | 0.97–2.01 | 0.071 | 0.677 | Higher in central obesity |
| *Prevotella albensis* | 1.36 | 0.97–1.89 | 0.074 | 0.677 | Higher in central obesity |
| *Rhodococcus C 375578 sp.* | 1.37 | 0.97–1.93 | 0.078 | 0.677 | Higher in central obesity |
| *Pauljensenia sp.* | 1.36 | 0.96–1.93 | 0.083 | 0.677 | Higher in central obesity |
| *Catonella morbi* | 1.36 | 0.96–1.94 | 0.084 | 0.677 | Higher in central obesity |
| *Prevotella scopos* | 1.34 | 0.96–1.88 | 0.086 | 0.677 | Higher in central obesity |
| *Abiotrophia defectiva* | 1.35 | 0.95–1.90 | 0.090 | 0.677 | Higher in central obesity |
| *Porphyromonas A 859423 pasteri* | 1.53 | 0.94–2.49 | 0.090 | 0.677 | Higher in central obesity |
| *Neisseria 563205 sp.* | 1.46 | 0.94–2.27 | 0.094 | 0.677 | Higher in central obesity |
| *Eggerthia catenaformis* | 1.34 | 0.95–1.90 | 0.096 | 0.677 | Higher in central obesity |
| *Lachnoanaerobaculum sp.* | 1.34 | 0.95–1.91 | 0.099 | 0.677 | Higher in central obesity |
| *Capnocytophaga leadbetteri* | 1.35 | 0.94–1.93 | 0.101 | 0.677 | Higher in central obesity |
| *Eikenella corrodens* | 0.75 | 0.53–1.06 | 0.104 | 0.677 | Lower in central obesity |
| *Leptotrichia A 993758 trevisanii* | 1.31 | 0.94–1.84 | 0.108 | 0.677 | Higher in central obesity |
| *Aggregatibacter aphrophilus* | 1.32 | 0.94–1.86 | 0.109 | 0.677 | Higher in central obesity |
| *Gemella morbillorum* | 1.33 | 0.94–1.89 | 0.112 | 0.677 | Higher in central obesity |
| *Streptococcus sanguinis H* | 1.31 | 0.94–1.84 | 0.113 | 0.677 | Higher in central obesity |
| *Prevotella melaninogenica* | 1.55 | 0.90–2.67 | 0.115 | 0.677 | Higher in central obesity |
| *Actinomyces graevenitzii* | 1.32 | 0.93–1.87 | 0.117 | 0.677 | Higher in central obesity |
| *Oribacterium parvum* | 1.31 | 0.94–1.82 | 0.117 | 0.677 | Higher in central obesity |
| *Prevotella micans* | 1.30 | 0.93–1.82 | 0.125 | 0.677 | Higher in central obesity |
| *SZUA-359 sp003246575* | 1.30 | 0.93–1.81 | 0.127 | 0.677 | Higher in central obesity |
| *Haemophilus A sputorum* | 1.28 | 0.92–1.79 | 0.142 | 0.677 | Higher in central obesity |
| *Ralstonia pseudosolanacearum* | 1.29 | 0.92–1.81 | 0.146 | 0.677 | Higher in central obesity |
| *Prevotella nanceiensis* | 1.30 | 0.91–1.86 | 0.149 | 0.677 | Higher in central obesity |
| *Nanosynbacter lyticus* | 1.28 | 0.91–1.79 | 0.155 | 0.677 | Higher in central obesity |
| *Metamycoplasma sp.* | 1.28 | 0.91–1.79 | 0.158 | 0.677 | Higher in central obesity |
| *Peptoanaerobacter sp.* | 1.27 | 0.91–1.78 | 0.160 | 0.677 | Higher in central obesity |
| *Tannerella serpentiformis* | 1.28 | 0.91–1.80 | 0.161 | 0.677 | Higher in central obesity |
| *Prevotella aurantiaca* | 1.27 | 0.91–1.77 | 0.165 | 0.677 | Higher in central obesity |
| *Simonsiella muelleri* | 1.27 | 0.91–1.77 | 0.167 | 0.677 | Higher in central obesity |
| *Faecimonas sp.* | 1.27 | 0.91–1.77 | 0.167 | 0.677 | Higher in central obesity |
| *Prevotella oulorum* | 1.27 | 0.90–1.79 | 0.169 | 0.677 | Higher in central obesity |
| *Filifactor villosus* | 1.26 | 0.90–1.76 | 0.172 | 0.677 | Higher in central obesity |
| *Schwartzia succinivorans* | 1.26 | 0.90–1.76 | 0.173 | 0.677 | Higher in central obesity |
| *Capnocytophaga sputigena* | 1.27 | 0.90–1.78 | 0.177 | 0.677 | Higher in central obesity |
| *Leptotrichia A 993758 buccalis* | 1.26 | 0.90–1.77 | 0.177 | 0.677 | Higher in central obesity |
| *Aggregatibacter segnis* | 1.26 | 0.90–1.76 | 0.177 | 0.677 | Higher in central obesity |
| *Pseudoleptotrichia sp.* | 1.26 | 0.90–1.75 | 0.179 | 0.677 | Higher in central obesity |
| *Fusobacterium C periodonticum D* | 1.30 | 0.88–1.92 | 0.184 | 0.677 | Higher in central obesity |
| *Streptococcus vestibularis* | 1.30 | 0.88–1.94 | 0.189 | 0.677 | Higher in central obesity |
| *Veillonella A rogosae* | 1.26 | 0.89–1.77 | 0.194 | 0.677 | Higher in central obesity |
| *Eikenella halliae* | 1.24 | 0.89–1.74 | 0.197 | 0.677 | Higher in central obesity |
| *Johnsonella sp.* | 1.24 | 0.89–1.74 | 0.202 | 0.677 | Higher in central obesity |
| *Haemophilus D 735815 parainfluenzae K 735050* | 1.24 | 0.89–1.73 | 0.203 | 0.677 | Higher in central obesity |
| *Prevotella saccharolytica* | 1.24 | 0.89–1.73 | 0.204 | 0.677 | Higher in central obesity |
| *Saccharimonas aalborgensis* | 1.24 | 0.88–1.74 | 0.210 | 0.677 | Higher in central obesity |
| *Lachnoanaerobaculum saburreum* | 1.24 | 0.89–1.73 | 0.212 | 0.677 | Higher in central obesity |
| *Lancefieldella sp.* | 1.23 | 0.88–1.72 | 0.218 | 0.677 | Higher in central obesity |
| *Prevotella intermedia* | 1.23 | 0.88–1.72 | 0.220 | 0.677 | Higher in central obesity |
| *Veillonella A dispar* | 1.23 | 0.88–1.72 | 0.221 | 0.677 | Higher in central obesity |
| *Bradyrhizobium sp.* | 1.23 | 0.88–1.72 | 0.224 | 0.677 | Higher in central obesity |
| *Peptoanaerobacter stomatis* | 1.23 | 0.88–1.72 | 0.226 | 0.677 | Higher in central obesity |
| *Fretibacterium fastidiosum* | 1.23 | 0.88–1.71 | 0.226 | 0.677 | Higher in central obesity |
| *Limosilactobacillus fermentum* | 0.81 | 0.57–1.15 | 0.231 | 0.677 | Lower in central obesity |
| *Fusobacterium C sp.* | 1.23 | 0.88–1.73 | 0.232 | 0.677 | Higher in central obesity |
| *Granulicatella elegans* | 1.23 | 0.88–1.72 | 0.234 | 0.677 | Higher in central obesity |
| *Schaalia odontolytica* | 0.82 | 0.58–1.14 | 0.235 | 0.677 | Lower in central obesity |
| *CAG-273 sp.* | 1.23 | 0.87–1.73 | 0.236 | 0.677 | Higher in central obesity |
| *Bifidobacterium dentium* | 1.22 | 0.88–1.70 | 0.236 | 0.677 | Higher in central obesity |
| *Dialister micraerophilus* | 0.81 | 0.57–1.15 | 0.236 | 0.677 | Lower in central obesity |
| *Treponema C lecithinolyticum* | 0.82 | 0.58–1.14 | 0.239 | 0.677 | Lower in central obesity |
| *Prevotella buccae* | 1.22 | 0.87–1.71 | 0.243 | 0.677 | Higher in central obesity |
| *JAACSU01 sp010119145* | 1.22 | 0.87–1.70 | 0.244 | 0.677 | Higher in central obesity |
| *Metamycoplasma salivarium* | 0.82 | 0.58–1.15 | 0.251 | 0.677 | Lower in central obesity |
| *Eikenella 561455 sp.* | 1.21 | 0.87–1.69 | 0.252 | 0.677 | Higher in central obesity |
| *Lautropia mirabilis* | 1.22 | 0.87–1.72 | 0.253 | 0.677 | Higher in central obesity |
| *Campylobacter B sp.* | 1.20 | 0.86–1.68 | 0.273 | 0.720 | Higher in central obesity |
| *Oribacterium sinus* | 1.22 | 0.86–1.73 | 0.276 | 0.720 | Higher in central obesity |
| *Treponema B 986141 denticola* | 1.20 | 0.86–1.67 | 0.281 | 0.723 | Higher in central obesity |
| *Mobiluncus sp.* | 1.20 | 0.86–1.67 | 0.288 | 0.731 | Higher in central obesity |
| *Prevotella maculosa* | 1.20 | 0.86–1.67 | 0.291 | 0.731 | Higher in central obesity |
| *Leptotrichia A 993758 wadei* | 1.20 | 0.85–1.70 | 0.297 | 0.734 | Higher in central obesity |
| *Selenomonas sputigena* | 1.19 | 0.85–1.67 | 0.305 | 0.734 | Higher in central obesity |
| *Campylobacter B gracilis* | 0.84 | 0.60–1.17 | 0.307 | 0.734 | Lower in central obesity |
| *F0422 sp001553345* | 1.19 | 0.85–1.66 | 0.307 | 0.734 | Higher in central obesity |
| *Gemella sp.* | 0.83 | 0.58–1.19 | 0.309 | 0.734 | Lower in central obesity |
| *Haemophilus A sp.* | 1.18 | 0.85–1.65 | 0.320 | 0.754 | Higher in central obesity |
| *Prevotella pallens* | 1.19 | 0.84–1.70 | 0.329 | 0.766 | Higher in central obesity |
| *HOT-345 sp003260355* | 1.18 | 0.84–1.65 | 0.340 | 0.782 | Higher in central obesity |
| *Granulicatella sp.* | 1.17 | 0.84–1.63 | 0.352 | 0.794 | Higher in central obesity |
| *Prevotella baroniae* | 1.17 | 0.84–1.63 | 0.356 | 0.794 | Higher in central obesity |
| *Alloprevotella tannerae* | 0.86 | 0.61–1.19 | 0.356 | 0.794 | Lower in central obesity |
| *Prevotella pleuritidis* | 1.16 | 0.84–1.62 | 0.371 | 0.816 | Higher in central obesity |
| *Dialister invisus* | 1.16 | 0.83–1.63 | 0.374 | 0.816 | Higher in central obesity |
| *Eubacterium N saphenum* | 1.16 | 0.83–1.62 | 0.382 | 0.826 | Higher in central obesity |
| *Treponema B 986142 vincentii* | 1.16 | 0.83–1.62 | 0.388 | 0.830 | Higher in central obesity |
| *Fusobacterium C animalis* | 0.87 | 0.62–1.21 | 0.393 | 0.833 | Lower in central obesity |
| *Streptococcus gordonii* | 0.87 | 0.63–1.21 | 0.413 | 0.856 | Lower in central obesity |
| *Treponema D socranskii 986572* | 1.15 | 0.82–1.60 | 0.418 | 0.856 | Higher in central obesity |
| *Limosilactobacillus sp.* | 0.87 | 0.62–1.22 | 0.420 | 0.856 | Lower in central obesity |
| *W11650 sp.* | 1.15 | 0.82–1.59 | 0.421 | 0.856 | Higher in central obesity |
| *Treponema B 986142 sp.* | 0.87 | 0.62–1.22 | 0.424 | 0.856 | Lower in central obesity |
| *Leptotrichia A 993758 shahii* | 0.87 | 0.63–1.22 | 0.428 | 0.856 | Lower in central obesity |
| *Streptococcus sobrinus* | 1.14 | 0.82–1.59 | 0.435 | 0.858 | Higher in central obesity |
| *Prevotella enoeca* | 1.14 | 0.82–1.58 | 0.443 | 0.858 | Higher in central obesity |
| *Eubacterium M brachy* | 1.14 | 0.82–1.59 | 0.444 | 0.858 | Higher in central obesity |
| *Rothia mucilaginosa* | 1.14 | 0.82–1.58 | 0.445 | 0.858 | Higher in central obesity |
| *Nanoperiomorbus sp.* | 1.13 | 0.81–1.58 | 0.466 | 0.875 | Higher in central obesity |
| *Neisseria subflava* | 1.13 | 0.81–1.57 | 0.466 | 0.875 | Higher in central obesity |
| *Bergeyella A 791830 sp.* | 1.13 | 0.81–1.58 | 0.470 | 0.875 | Higher in central obesity |
| *Campylobacter A sp.* | 1.13 | 0.81–1.59 | 0.470 | 0.875 | Higher in central obesity |
| *Capnocytophaga haemolytica* | 1.13 | 0.81–1.57 | 0.478 | 0.877 | Higher in central obesity |
| *Nanosynbacter sp010202645* | 1.13 | 0.81–1.57 | 0.480 | 0.877 | Higher in central obesity |
| *Prevotella marshii* | 1.12 | 0.81–1.57 | 0.492 | 0.889 | Higher in central obesity |
| *Butyrivibrio A 168226 sp.* | 1.12 | 0.80–1.57 | 0.494 | 0.889 | Higher in central obesity |
| *Rothia aeria* | 1.12 | 0.80–1.56 | 0.513 | 0.892 | Higher in central obesity |
| *Olsenella H 405123 uli 405121* | 1.12 | 0.80–1.55 | 0.515 | 0.892 | Higher in central obesity |
| *Johnsonella ignava* | 1.11 | 0.80–1.55 | 0.521 | 0.892 | Higher in central obesity |
| *Anaeroglobus micronuciformis* | 1.12 | 0.80–1.56 | 0.523 | 0.892 | Higher in central obesity |
| *Porphyromonas A 859423 catoniae* | 1.11 | 0.80–1.55 | 0.530 | 0.892 | Higher in central obesity |
| *Tannerella forsythia* | 1.11 | 0.80–1.55 | 0.531 | 0.892 | Higher in central obesity |
| *Oribacterium asaccharolyticum* | 1.11 | 0.80–1.56 | 0.533 | 0.892 | Higher in central obesity |
| *Leptotrichia A 993758 sp.* | 1.11 | 0.80–1.56 | 0.533 | 0.892 | Higher in central obesity |
| *Campylobacter A concisus* | 1.11 | 0.80–1.54 | 0.539 | 0.892 | Higher in central obesity |
| *Prevotella oris* | 1.11 | 0.79–1.55 | 0.541 | 0.892 | Higher in central obesity |
| *Centipeda periodontii* | 1.11 | 0.79–1.55 | 0.542 | 0.892 | Higher in central obesity |
| *Streptococcus constellatus* | 1.11 | 0.79–1.54 | 0.551 | 0.892 | Higher in central obesity |
| *Cryptobacterium curtum* | 0.91 | 0.65–1.27 | 0.562 | 0.892 | Lower in central obesity |
| *Peptostreptococcus stomatis* | 1.10 | 0.79–1.54 | 0.567 | 0.892 | Higher in central obesity |
| *Parvimonas micra* | 1.10 | 0.79–1.54 | 0.570 | 0.892 | Higher in central obesity |
| *Cryptobacteroides sp.* | 0.91 | 0.65–1.27 | 0.571 | 0.892 | Lower in central obesity |
| *Howardella ureilytica* | 0.91 | 0.65–1.27 | 0.579 | 0.892 | Lower in central obesity |
| *Slackia A exigua* | 0.91 | 0.65–1.27 | 0.579 | 0.892 | Lower in central obesity |
| *Lachnoanaerobaculum orale* | 1.10 | 0.79–1.53 | 0.582 | 0.892 | Higher in central obesity |
| *Haemophilus D 734546 sp.* | 1.10 | 0.79–1.53 | 0.588 | 0.892 | Higher in central obesity |
| *Veillonella A sp.* | 1.10 | 0.79–1.52 | 0.590 | 0.892 | Higher in central obesity |
| *Alloscardovia omnicolens* | 0.91 | 0.65–1.28 | 0.590 | 0.892 | Lower in central obesity |
| *Nanosyncoccus sp007845165* | 1.10 | 0.78–1.53 | 0.592 | 0.892 | Higher in central obesity |
| *Corynebacterium durum* | 1.09 | 0.78–1.53 | 0.596 | 0.892 | Higher in central obesity |
| *Centipeda artemidis* | 1.09 | 0.78–1.52 | 0.600 | 0.892 | Higher in central obesity |
| *Streptococcus sp.* | 1.09 | 0.78–1.52 | 0.608 | 0.894 | Higher in central obesity |
| *Kingella A sp.* | 1.09 | 0.78–1.52 | 0.610 | 0.894 | Higher in central obesity |
| *Scardovia wiggsiae* | 1.09 | 0.78–1.51 | 0.622 | 0.904 | Higher in central obesity |
| *Streptococcus mutans* | 1.09 | 0.78–1.51 | 0.625 | 0.904 | Higher in central obesity |
| *Lancefieldella rimae* | 0.92 | 0.66–1.29 | 0.632 | 0.906 | Lower in central obesity |
| *Bulleidia moorei* | 1.08 | 0.77–1.52 | 0.637 | 0.906 | Higher in central obesity |
| *Actinomyces massiliensis* | 1.08 | 0.78–1.51 | 0.640 | 0.906 | Higher in central obesity |
| *Mogibacterium diversum* | 1.08 | 0.77–1.51 | 0.652 | 0.918 | Higher in central obesity |
| *Corynebacterium argentoratense* | 0.93 | 0.67–1.30 | 0.668 | 0.925 | Lower in central obesity |
| *Staphylococcus sp.* | 0.93 | 0.67–1.30 | 0.671 | 0.925 | Lower in central obesity |
| *Actinomyces dentalis* | 0.93 | 0.67–1.30 | 0.674 | 0.925 | Lower in central obesity |
| *Eubacterium yurii* | 1.07 | 0.77–1.49 | 0.684 | 0.925 | Higher in central obesity |
| *Stomatobaculum longum* | 1.07 | 0.77–1.50 | 0.690 | 0.925 | Higher in central obesity |
| *Prevotella salivae* | 0.94 | 0.67–1.30 | 0.694 | 0.925 | Lower in central obesity |
| *Gemella sanguinis* | 1.07 | 0.76–1.51 | 0.694 | 0.925 | Higher in central obesity |
| *Allisonella pneumosintes* | 1.07 | 0.77–1.49 | 0.697 | 0.925 | Higher in central obesity |
| *Bulleidia extructa* | 1.07 | 0.77–1.49 | 0.701 | 0.925 | Higher in central obesity |
| *Streptococcus intermedius* | 1.07 | 0.77–1.49 | 0.704 | 0.925 | Higher in central obesity |
| *Porphyromonas A 859424 endodontalis* | 1.06 | 0.76–1.48 | 0.716 | 0.925 | Higher in central obesity |
| *Alloprevotella sp.* | 1.06 | 0.76–1.48 | 0.723 | 0.925 | Higher in central obesity |
| *Prevotella denticola* | 0.94 | 0.68–1.31 | 0.723 | 0.925 | Lower in central obesity |
| *Kingella B 563201 sp.* | 1.06 | 0.76–1.48 | 0.726 | 0.925 | Higher in central obesity |
| *Aggregatibacter 736122 sp.* | 0.94 | 0.68–1.31 | 0.730 | 0.925 | Lower in central obesity |
| *Moraxella C 651924 sp.* | 0.94 | 0.68–1.32 | 0.730 | 0.925 | Lower in central obesity |
| *Corynebacterium sp.* | 1.06 | 0.76–1.47 | 0.734 | 0.925 | Higher in central obesity |
| *Pseudoleptotrichia goodfellowii* | 0.94 | 0.68–1.32 | 0.735 | 0.925 | Lower in central obesity |
| *Rothia dentocariosa* | 1.06 | 0.76–1.47 | 0.746 | 0.933 | Higher in central obesity |
| *Lancefieldella sp000564995* | 0.95 | 0.68–1.32 | 0.753 | 0.933 | Lower in central obesity |
| *Lactobacillus sp.* | 0.95 | 0.68–1.32 | 0.754 | 0.933 | Lower in central obesity |
| *Porphyromonas A 859424 sp.* | 0.95 | 0.68–1.33 | 0.760 | 0.935 | Lower in central obesity |
| *Shuttleworthia satelles* | 1.05 | 0.75–1.46 | 0.785 | 0.957 | Higher in central obesity |
| *Actinomyces naeslundii* | 1.05 | 0.75–1.46 | 0.787 | 0.957 | Higher in central obesity |
| *Treponema D amylovorum* | 1.04 | 0.75–1.45 | 0.804 | 0.971 | Higher in central obesity |
| *Treponema B 986141 putidum* | 0.96 | 0.69–1.34 | 0.811 | 0.971 | Lower in central obesity |
| *Rothia sp001808955* | 1.04 | 0.74–1.45 | 0.824 | 0.971 | Higher in central obesity |
| *Actinomyces gerencseriae* | 1.04 | 0.74–1.44 | 0.831 | 0.971 | Higher in central obesity |
| *Lancefieldella parvula* | 1.04 | 0.74–1.44 | 0.836 | 0.971 | Higher in central obesity |
| *Prevotella jejuni* | 1.03 | 0.74–1.44 | 0.842 | 0.971 | Higher in central obesity |
| *Bulleidia intestinalis* | 1.03 | 0.74–1.44 | 0.847 | 0.971 | Higher in central obesity |
| *Prevotella loescheii* | 1.03 | 0.74–1.44 | 0.848 | 0.971 | Higher in central obesity |
| *Capnocytophaga ochracea* | 0.97 | 0.70–1.35 | 0.851 | 0.971 | Lower in central obesity |
| *Treponema D socranskii 986563* | 1.03 | 0.74–1.44 | 0.855 | 0.971 | Higher in central obesity |
| *Leptotrichia A 993758 hofstadii* | 1.03 | 0.74–1.43 | 0.862 | 0.971 | Higher in central obesity |
| *Prevotella sp.* | 1.03 | 0.74–1.43 | 0.866 | 0.971 | Higher in central obesity |
| *Corynebacterium matruchotii* | 1.03 | 0.74–1.43 | 0.869 | 0.971 | Higher in central obesity |
| *Cardiobacterium valvarum* | 0.97 | 0.70–1.36 | 0.871 | 0.971 | Lower in central obesity |
| *Arachnia propionica* | 0.97 | 0.70–1.36 | 0.871 | 0.971 | Lower in central obesity |
| *Leptotrichia A 993758 hongkongensis* | 0.97 | 0.70–1.35 | 0.873 | 0.971 | Lower in central obesity |
| *Nanosynbacter sp.* | 1.03 | 0.74–1.43 | 0.878 | 0.971 | Higher in central obesity |
| *Centipeda noxia* | 0.98 | 0.70–1.36 | 0.885 | 0.971 | Lower in central obesity |
| *Haemophilus A paraphrohaemolyticus* | 1.02 | 0.74–1.43 | 0.888 | 0.971 | Higher in central obesity |
| *Capnocytophaga 820688 sp.* | 1.02 | 0.74–1.42 | 0.891 | 0.971 | Higher in central obesity |
| *Neisseria sp000186165* | 1.02 | 0.73–1.42 | 0.894 | 0.971 | Higher in central obesity |
| *Aggregatibacter 736224 sp.* | 0.98 | 0.70–1.36 | 0.900 | 0.973 | Lower in central obesity |
| *Eubacterium B infirmum* | 1.02 | 0.73–1.42 | 0.924 | 0.994 | Higher in central obesity |
| *Prevotella veroralis* | 0.99 | 0.71–1.37 | 0.935 | 0.995 | Lower in central obesity |
| *Capnocytophaga endodontalis* | 1.01 | 0.73–1.41 | 0.941 | 0.995 | Higher in central obesity |
| *Streptococcus massiliensis* | 1.01 | 0.73–1.41 | 0.943 | 0.995 | Higher in central obesity |
| *Fudania jinshanensis* | 0.99 | 0.71–1.38 | 0.953 | 0.995 | Lower in central obesity |
| *Centipeda sp.* | 0.99 | 0.71–1.38 | 0.962 | 0.995 | Lower in central obesity |
| *Streptococcus anginosus* | 0.99 | 0.71–1.38 | 0.964 | 0.995 | Lower in central obesity |
| *Veillonella A atypica* | 1.01 | 0.72–1.40 | 0.965 | 0.995 | Higher in central obesity |
| *Neisseria bacilliformis* | 0.99 | 0.71–1.38 | 0.966 | 0.995 | Lower in central obesity |
| *Prevotella vespertina* | 0.99 | 0.71–1.38 | 0.967 | 0.995 | Lower in central obesity |
| *Actinomyces oris A 386607* | 0.99 | 0.71–1.39 | 0.973 | 0.997 | Lower in central obesity |
| *Prevotella histicola* | 1.00 | 0.72–1.40 | 0.981 | 0.999 | Higher in central obesity |
| *Prevotella nigrescens* | 1.00 | 0.72–1.39 | 0.991 | 0.999 | Lower in central obesity |
| *Centipeda infelix* | 1.00 | 0.72–1.39 | 0.998 | 0.999 | Lower in central obesity |
| *Streptococcus parasanguinis* | 1.00 | 0.72–1.39 | 0.998 | 0.999 | Higher in central obesity |
| *Treponema C maltophilum* | 1.00 | 0.72–1.39 | 0.999 | 0.999 | Lower in central obesity |

**Table S2.** Firth bias-reduced logistic regression for all 214 taxa, each modelled individually and adjusted for the full covariate set (age, sex, diabetes status, elevated blood pressure, periodontal disease, smoking, sport frequency, fast food, processed snack/sweets and sugary drink scores, daytime napping). p-values are from the penalized likelihood ratio (PLR) test; confidence intervals are Wald-based; q = Benjamini–Hochberg false discovery rate. Ordered by p-value.

| **Taxon** | **OR** | **95% CI** | **SE (log OR)** | **p (PLR)** | **q (BH)** | **Direction** |
| --- | --- | --- | --- | --- | --- | --- |
| *Prevotella oralis* | 1.77 | 1.17–2.65 | 0.208 | 0.004 | 0.760 | Higher in central obesity |
| *Streptococcus peroris* | 1.58 | 1.07–2.32 | 0.197 | 0.015 | 0.760 | Higher in central obesity |
| *Anaeroglobus geminatus* | 1.55 | 1.05–2.28 | 0.197 | 0.020 | 0.760 | Higher in central obesity |
| *Bifidobacterium dentium* | 1.49 | 1.01–2.21 | 0.199 | 0.036 | 0.760 | Higher in central obesity |
| *Eggerthia catenaformis* | 1.47 | 0.99–2.20 | 0.204 | 0.039 | 0.760 | Higher in central obesity |
| *Ralstonia pseudosolanacearum* | 1.45 | 0.98–2.15 | 0.201 | 0.048 | 0.760 | Higher in central obesity |
| *Prevotella shahii* | 1.45 | 0.98–2.13 | 0.197 | 0.050 | 0.760 | Higher in central obesity |
| *Leptotrichia A 993758 buccalis* | 1.48 | 0.98–2.24 | 0.210 | 0.050 | 0.760 | Higher in central obesity |
| *Peptoanaerobacter sp.* | 1.46 | 0.97–2.20 | 0.208 | 0.053 | 0.760 | Higher in central obesity |
| *Streptococcus vestibularis* | 1.46 | 0.93–2.29 | 0.230 | 0.059 | 0.760 | Higher in central obesity |
| *Porphyromonas A 859423 sp.* | 1.42 | 0.97–2.07 | 0.193 | 0.061 | 0.760 | Higher in central obesity |
| *Schwartzia succinivorans* | 1.40 | 0.96–2.06 | 0.195 | 0.071 | 0.760 | Higher in central obesity |
| *Prevotella albensis* | 1.40 | 0.95–2.05 | 0.195 | 0.073 | 0.760 | Higher in central obesity |
| *Haemophilus A sp.* | 1.43 | 0.95–2.18 | 0.213 | 0.076 | 0.760 | Higher in central obesity |
| *Abiotrophia defectiva* | 1.42 | 0.94–2.14 | 0.208 | 0.078 | 0.760 | Higher in central obesity |
| *Neisseria elongata* | 1.39 | 0.94–2.07 | 0.201 | 0.086 | 0.760 | Higher in central obesity |
| *SZUA-359 sp003246575* | 1.38 | 0.94–2.03 | 0.196 | 0.086 | 0.760 | Higher in central obesity |
| *Capnocytophaga gingivalis* | 1.41 | 0.93–2.13 | 0.212 | 0.088 | 0.760 | Higher in central obesity |
| *Eubacterium B sulci* | 1.37 | 0.93–2.01 | 0.197 | 0.092 | 0.760 | Higher in central obesity |
| *Cardiobacterium hominis* | 1.40 | 0.93–2.10 | 0.208 | 0.093 | 0.760 | Higher in central obesity |
| *GCA-2749205 sp.* | 1.36 | 0.93–1.98 | 0.194 | 0.097 | 0.760 | Higher in central obesity |
| *Oribacterium parvum* | 1.36 | 0.93–1.99 | 0.194 | 0.101 | 0.760 | Higher in central obesity |
| *JAACSU01 sp010119145* | 1.36 | 0.91–2.02 | 0.202 | 0.113 | 0.760 | Higher in central obesity |
| *Prevotella intermedia* | 1.34 | 0.92–1.95 | 0.192 | 0.114 | 0.760 | Higher in central obesity |
| *Rhodococcus C 375578 sp.* | 1.34 | 0.91–1.99 | 0.199 | 0.114 | 0.760 | Higher in central obesity |
| *Prevotella pleuritidis* | 1.36 | 0.91–2.05 | 0.207 | 0.119 | 0.760 | Higher in central obesity |
| *Streptococcus sanguinis H* | 1.36 | 0.91–2.05 | 0.208 | 0.121 | 0.760 | Higher in central obesity |
| *Eikenella halliae* | 1.33 | 0.91–1.95 | 0.194 | 0.123 | 0.760 | Higher in central obesity |
| *Faecimonas sp.* | 1.32 | 0.91–1.91 | 0.190 | 0.127 | 0.760 | Higher in central obesity |
| *Gemella morbillorum* | 1.33 | 0.90–1.94 | 0.195 | 0.128 | 0.760 | Higher in central obesity |
| *Treponema C lecithinolyticum* | 0.74 | 0.50–1.11 | 0.205 | 0.132 | 0.760 | Lower in central obesity |
| *Filifactor villosus* | 1.32 | 0.90–1.92 | 0.192 | 0.139 | 0.760 | Higher in central obesity |
| *Metamycoplasma sp.* | 1.32 | 0.90–1.95 | 0.198 | 0.139 | 0.760 | Higher in central obesity |
| *Bergeyella A 791830 sp.* | 1.33 | 0.90–1.99 | 0.204 | 0.141 | 0.760 | Higher in central obesity |
| *Bradyrhizobium sp.* | 1.31 | 0.90–1.91 | 0.193 | 0.143 | 0.760 | Higher in central obesity |
| *Prevotella maculosa* | 1.33 | 0.90–1.97 | 0.200 | 0.144 | 0.760 | Higher in central obesity |
| *Capnocytophaga leadbetteri* | 1.32 | 0.89–1.98 | 0.205 | 0.145 | 0.760 | Higher in central obesity |
| *Lachnoanaerobaculum saburreum* | 1.30 | 0.89–1.89 | 0.192 | 0.148 | 0.760 | Higher in central obesity |
| *Aggregatibacter aphrophilus* | 1.29 | 0.88–1.91 | 0.199 | 0.169 | 0.760 | Higher in central obesity |
| *Haemophilus A sputorum* | 1.31 | 0.88–1.97 | 0.207 | 0.171 | 0.760 | Higher in central obesity |
| *Campylobacter A showae* | 1.33 | 0.87–2.02 | 0.214 | 0.171 | 0.760 | Higher in central obesity |
| *Oribacterium sp.* | 1.30 | 0.88–1.93 | 0.201 | 0.171 | 0.760 | Higher in central obesity |
| *F0422 sp001553345* | 1.30 | 0.88–1.93 | 0.201 | 0.173 | 0.760 | Higher in central obesity |
| *Catonella morbi* | 1.32 | 0.87–1.99 | 0.211 | 0.173 | 0.760 | Higher in central obesity |
| *Saccharimonas aalborgensis* | 1.31 | 0.87–1.97 | 0.207 | 0.174 | 0.760 | Higher in central obesity |
| *Treponema B 986141 denticola* | 1.29 | 0.88–1.88 | 0.194 | 0.179 | 0.760 | Higher in central obesity |
| *Oribacterium sinus* | 1.31 | 0.86–1.99 | 0.214 | 0.180 | 0.760 | Higher in central obesity |
| *CAG-273 sp.* | 1.31 | 0.87–1.98 | 0.211 | 0.183 | 0.760 | Higher in central obesity |
| *Prevotella oulorum* | 1.31 | 0.87–1.99 | 0.213 | 0.184 | 0.760 | Higher in central obesity |
| *Pauljensenia sp.* | 1.32 | 0.86–2.01 | 0.217 | 0.188 | 0.760 | Higher in central obesity |
| *Capnocytophaga sputigena* | 1.28 | 0.87–1.89 | 0.198 | 0.194 | 0.760 | Higher in central obesity |
| *Neisseria oralis* | 1.28 | 0.87–1.90 | 0.200 | 0.195 | 0.760 | Higher in central obesity |
| *Haemophilus D 735815 parainfluenzae K 735050* | 1.27 | 0.87–1.86 | 0.194 | 0.198 | 0.760 | Higher in central obesity |
| *Aggregatibacter segnis* | 1.28 | 0.87–1.90 | 0.201 | 0.199 | 0.760 | Higher in central obesity |
| *Nanosynbacter lyticus* | 1.26 | 0.87–1.84 | 0.192 | 0.201 | 0.760 | Higher in central obesity |
| *Prevotella saccharolytica* | 1.27 | 0.87–1.86 | 0.195 | 0.202 | 0.760 | Higher in central obesity |
| *Mobiluncus sp.* | 1.26 | 0.87–1.83 | 0.191 | 0.202 | 0.760 | Higher in central obesity |
| *Simonsiella muelleri* | 1.28 | 0.86–1.90 | 0.202 | 0.206 | 0.761 | Higher in central obesity |
| *Granulicatella elegans* | 1.25 | 0.86–1.83 | 0.194 | 0.223 | 0.809 | Higher in central obesity |
| *Alloprevotella rava* | 1.26 | 0.85–1.87 | 0.200 | 0.231 | 0.814 | Higher in central obesity |
| *Scardovia wiggsiae* | 1.26 | 0.85–1.86 | 0.199 | 0.232 | 0.814 | Higher in central obesity |
| *Olsenella H 405123 uli 405121* | 1.25 | 0.85–1.82 | 0.194 | 0.236 | 0.814 | Higher in central obesity |
| *Peptoanaerobacter stomatis* | 1.25 | 0.84–1.87 | 0.203 | 0.245 | 0.831 | Higher in central obesity |
| *Streptococcus sobrinus* | 1.24 | 0.85–1.81 | 0.194 | 0.254 | 0.839 | Higher in central obesity |
| *Porphyromonas A 859423 pasteri* | 1.23 | 0.80–1.90 | 0.221 | 0.272 | 0.839 | Higher in central obesity |
| *Johnsonella sp.* | 1.23 | 0.84–1.79 | 0.193 | 0.273 | 0.839 | Higher in central obesity |
| *Prevotella melaninogenica* | 1.33 | 0.76–2.33 | 0.285 | 0.275 | 0.839 | Higher in central obesity |
| *Neisseria 563205 sp.* | 1.30 | 0.78–2.17 | 0.260 | 0.275 | 0.839 | Higher in central obesity |
| *Prevotella micans* | 1.22 | 0.84–1.78 | 0.192 | 0.278 | 0.839 | Higher in central obesity |
| *Actinomyces graevenitzii* | 1.26 | 0.82–1.94 | 0.220 | 0.279 | 0.839 | Higher in central obesity |
| *Eikenella corrodens* | 0.81 | 0.54–1.21 | 0.204 | 0.284 | 0.839 | Lower in central obesity |
| *Prevotella buccae* | 1.23 | 0.83–1.82 | 0.202 | 0.286 | 0.839 | Higher in central obesity |
| *Centipeda artemidis* | 1.24 | 0.82–1.87 | 0.210 | 0.286 | 0.839 | Higher in central obesity |
| *Streptococcus constellatus* | 1.23 | 0.83–1.83 | 0.203 | 0.291 | 0.840 | Higher in central obesity |
| *Alloprevotella tannerae* | 0.82 | 0.56–1.21 | 0.198 | 0.298 | 0.850 | Lower in central obesity |
| *Allisonella pneumosintes* | 1.22 | 0.83–1.79 | 0.196 | 0.305 | 0.855 | Higher in central obesity |
| *Lautropia mirabilis* | 1.22 | 0.81–1.84 | 0.209 | 0.311 | 0.855 | Higher in central obesity |
| *Lancefieldella parvula* | 1.21 | 0.83–1.76 | 0.193 | 0.312 | 0.855 | Higher in central obesity |
| *Fusobacterium C sp.* | 1.22 | 0.81–1.83 | 0.207 | 0.323 | 0.859 | Higher in central obesity |
| *Nanoperiomorbus sp.* | 1.20 | 0.82–1.77 | 0.197 | 0.329 | 0.859 | Higher in central obesity |
| *Leptotrichia A 993758 trevisanii* | 1.20 | 0.82–1.75 | 0.193 | 0.339 | 0.859 | Higher in central obesity |
| *Prevotella marshii* | 1.20 | 0.82–1.76 | 0.196 | 0.343 | 0.859 | Higher in central obesity |
| *Prevotella scopos* | 1.21 | 0.81–1.80 | 0.205 | 0.345 | 0.859 | Higher in central obesity |
| *Treponema B 986142 sp.* | 0.84 | 0.58–1.23 | 0.192 | 0.349 | 0.859 | Lower in central obesity |
| *Capnocytophaga haemolytica* | 1.19 | 0.81–1.73 | 0.193 | 0.356 | 0.859 | Higher in central obesity |
| *Selenomonas sputigena* | 1.20 | 0.80–1.81 | 0.207 | 0.357 | 0.859 | Higher in central obesity |
| *Actinomyces massiliensis* | 1.19 | 0.80–1.77 | 0.201 | 0.366 | 0.859 | Higher in central obesity |
| *Prevotella enoeca* | 1.18 | 0.81–1.72 | 0.192 | 0.372 | 0.859 | Higher in central obesity |
| *Centipeda infelix* | 1.19 | 0.80–1.77 | 0.203 | 0.380 | 0.859 | Higher in central obesity |
| *Leptotrichia A 993758 wadei* | 1.19 | 0.79–1.80 | 0.210 | 0.381 | 0.859 | Higher in central obesity |
| *Neisseria subflava* | 1.17 | 0.81–1.71 | 0.192 | 0.389 | 0.859 | Higher in central obesity |
| *Corynebacterium durum* | 1.19 | 0.79–1.77 | 0.205 | 0.390 | 0.859 | Higher in central obesity |
| *Leptotrichia A 993758 sp.* | 1.18 | 0.79–1.76 | 0.203 | 0.390 | 0.859 | Higher in central obesity |
| *HOT-345 sp003260355* | 1.18 | 0.80–1.75 | 0.201 | 0.394 | 0.859 | Higher in central obesity |
| *Lachnoanaerobaculum sp.* | 1.19 | 0.78–1.81 | 0.213 | 0.394 | 0.859 | Higher in central obesity |
| *Veillonella A sp.* | 1.17 | 0.80–1.71 | 0.193 | 0.399 | 0.859 | Higher in central obesity |
| *Prevotella sp.* | 1.17 | 0.80–1.71 | 0.194 | 0.403 | 0.859 | Higher in central obesity |
| *Streptococcus mutans* | 1.18 | 0.79–1.77 | 0.206 | 0.410 | 0.859 | Higher in central obesity |
| *Fretibacterium fastidiosum* | 1.17 | 0.79–1.74 | 0.201 | 0.413 | 0.859 | Higher in central obesity |
| *Treponema B 986142 vincentii* | 1.16 | 0.79–1.69 | 0.192 | 0.434 | 0.859 | Higher in central obesity |
| *Actinomyces gerencseriae* | 1.17 | 0.78–1.73 | 0.203 | 0.434 | 0.859 | Higher in central obesity |
| *Treponema D socranskii 986572* | 1.16 | 0.79–1.69 | 0.193 | 0.434 | 0.859 | Higher in central obesity |
| *Pseudoleptotrichia goodfellowii* | 0.86 | 0.59–1.27 | 0.196 | 0.437 | 0.859 | Lower in central obesity |
| *Kingella B 563201 sp.* | 1.16 | 0.79–1.71 | 0.199 | 0.442 | 0.859 | Higher in central obesity |
| *Anaeroglobus micronuciformis* | 1.16 | 0.78–1.73 | 0.203 | 0.442 | 0.859 | Higher in central obesity |
| *Fusobacterium C animalis* | 0.86 | 0.59–1.27 | 0.196 | 0.445 | 0.859 | Lower in central obesity |
| *Campylobacter B gracilis* | 0.86 | 0.58–1.28 | 0.200 | 0.446 | 0.859 | Lower in central obesity |
| *Capnocytophaga 820688 sp.* | 1.15 | 0.79–1.68 | 0.194 | 0.448 | 0.859 | Higher in central obesity |
| *Tannerella serpentiformis* | 1.16 | 0.78–1.72 | 0.201 | 0.448 | 0.859 | Higher in central obesity |
| *Actinomyces oris A 386607* | 1.16 | 0.78–1.73 | 0.203 | 0.449 | 0.859 | Higher in central obesity |
| *Prevotella veroralis* | 0.87 | 0.60–1.27 | 0.192 | 0.449 | 0.859 | Lower in central obesity |
| *Granulicatella sp.* | 1.15 | 0.79–1.69 | 0.194 | 0.452 | 0.859 | Higher in central obesity |
| *Porphyromonas A 859424 sp.* | 0.87 | 0.59–1.28 | 0.198 | 0.454 | 0.859 | Lower in central obesity |
| *Veillonella A dispar* | 1.15 | 0.79–1.68 | 0.193 | 0.461 | 0.863 | Higher in central obesity |
| *Dialister invisus* | 1.16 | 0.77–1.73 | 0.206 | 0.464 | 0.863 | Higher in central obesity |
| *Campylobacter A sp.* | 1.16 | 0.77–1.74 | 0.209 | 0.468 | 0.864 | Higher in central obesity |
| *Prevotella nanceiensis* | 1.15 | 0.76–1.72 | 0.207 | 0.493 | 0.890 | Higher in central obesity |
| *W11650 sp.* | 1.14 | 0.78–1.66 | 0.192 | 0.493 | 0.890 | Higher in central obesity |
| *Actinomyces naeslundii* | 1.14 | 0.77–1.71 | 0.205 | 0.498 | 0.890 | Higher in central obesity |
| *Haemophilus D 734546 sp.* | 1.14 | 0.78–1.66 | 0.194 | 0.499 | 0.890 | Higher in central obesity |
| *Prevotella denticola* | 0.88 | 0.61–1.28 | 0.191 | 0.507 | 0.895 | Lower in central obesity |
| *Bulleidia extructa* | 1.13 | 0.77–1.66 | 0.196 | 0.521 | 0.895 | Higher in central obesity |
| *Prevotella pallens* | 1.13 | 0.76–1.66 | 0.198 | 0.528 | 0.895 | Higher in central obesity |
| *Streptococcus sp.* | 1.13 | 0.75–1.71 | 0.208 | 0.533 | 0.895 | Higher in central obesity |
| *Eubacterium yurii* | 1.12 | 0.77–1.64 | 0.194 | 0.533 | 0.895 | Higher in central obesity |
| *Kingella A sp.* | 1.13 | 0.76–1.67 | 0.200 | 0.534 | 0.895 | Higher in central obesity |
| *Gemella sp.* | 0.89 | 0.59–1.34 | 0.209 | 0.542 | 0.895 | Lower in central obesity |
| *Prevotella baroniae* | 1.12 | 0.77–1.62 | 0.189 | 0.543 | 0.895 | Higher in central obesity |
| *Pseudoleptotrichia sp.* | 1.12 | 0.77–1.62 | 0.191 | 0.548 | 0.895 | Higher in central obesity |
| *Metamycoplasma salivarium* | 0.89 | 0.61–1.31 | 0.197 | 0.550 | 0.895 | Lower in central obesity |
| *Prevotella histicola* | 1.12 | 0.76–1.64 | 0.196 | 0.552 | 0.895 | Higher in central obesity |
| *Aggregatibacter 736224 sp.* | 1.12 | 0.76–1.64 | 0.196 | 0.555 | 0.895 | Higher in central obesity |
| *Porphyromonas A 859423 catoniae* | 1.12 | 0.76–1.64 | 0.195 | 0.558 | 0.895 | Higher in central obesity |
| *Eikenella 561455 sp.* | 1.11 | 0.76–1.63 | 0.195 | 0.564 | 0.895 | Higher in central obesity |
| *Cryptobacteroides sp.* | 0.90 | 0.61–1.33 | 0.201 | 0.574 | 0.895 | Lower in central obesity |
| *Rothia dentocariosa* | 1.12 | 0.75–1.68 | 0.207 | 0.575 | 0.895 | Higher in central obesity |
| *Veillonella A atypica* | 1.11 | 0.76–1.63 | 0.196 | 0.576 | 0.895 | Higher in central obesity |
| *Prevotella aurantiaca* | 1.11 | 0.76–1.63 | 0.195 | 0.577 | 0.895 | Higher in central obesity |
| *Neisseria bacilliformis* | 1.10 | 0.76–1.61 | 0.192 | 0.594 | 0.914 | Higher in central obesity |
| *Howardella ureilytica* | 0.90 | 0.61–1.34 | 0.203 | 0.600 | 0.918 | Lower in central obesity |
| *Rothia aeria* | 1.10 | 0.75–1.63 | 0.198 | 0.610 | 0.926 | Higher in central obesity |
| *Prevotella jejuni* | 1.11 | 0.74–1.66 | 0.207 | 0.614 | 0.926 | Higher in central obesity |
| *Dialister micraerophilus* | 0.91 | 0.62–1.34 | 0.196 | 0.630 | 0.930 | Lower in central obesity |
| *Lancefieldella sp000564995* | 0.91 | 0.62–1.34 | 0.197 | 0.632 | 0.930 | Lower in central obesity |
| *Corynebacterium argentoratense* | 0.92 | 0.63–1.33 | 0.190 | 0.636 | 0.930 | Lower in central obesity |
| *Eubacterium M brachy* | 1.10 | 0.73–1.65 | 0.207 | 0.637 | 0.930 | Higher in central obesity |
| *Lactobacillus sp.* | 1.09 | 0.75–1.59 | 0.192 | 0.640 | 0.930 | Higher in central obesity |
| *Lancefieldella sp.* | 1.09 | 0.75–1.58 | 0.190 | 0.645 | 0.930 | Higher in central obesity |
| *Alloprevotella sp.* | 1.09 | 0.74–1.61 | 0.198 | 0.648 | 0.930 | Higher in central obesity |
| *Nanosynbacter sp010202645* | 1.09 | 0.74–1.60 | 0.198 | 0.657 | 0.930 | Higher in central obesity |
| *Eubacterium B infirmum* | 0.92 | 0.63–1.35 | 0.196 | 0.662 | 0.930 | Lower in central obesity |
| *Shuttleworthia satelles* | 1.09 | 0.74–1.60 | 0.197 | 0.662 | 0.930 | Higher in central obesity |
| *Parvimonas micra* | 1.08 | 0.74–1.57 | 0.191 | 0.669 | 0.930 | Higher in central obesity |
| *Lancefieldella rimae* | 0.92 | 0.63–1.35 | 0.193 | 0.671 | 0.930 | Lower in central obesity |
| *Treponema D socranskii 986563* | 0.93 | 0.64–1.34 | 0.189 | 0.674 | 0.930 | Lower in central obesity |
| *Campylobacter A concisus* | 1.08 | 0.74–1.56 | 0.191 | 0.688 | 0.932 | Higher in central obesity |
| *Actinomyces dentalis* | 1.08 | 0.74–1.56 | 0.190 | 0.689 | 0.932 | Higher in central obesity |
| *Tannerella forsythia* | 1.08 | 0.74–1.58 | 0.195 | 0.696 | 0.932 | Higher in central obesity |
| *Eubacterium N saphenum* | 1.08 | 0.73–1.58 | 0.196 | 0.700 | 0.932 | Higher in central obesity |
| *Porphyromonas A 859424 endodontalis* | 1.07 | 0.74–1.56 | 0.192 | 0.710 | 0.932 | Higher in central obesity |
| *Corynebacterium matruchotii* | 1.07 | 0.73–1.59 | 0.199 | 0.716 | 0.932 | Higher in central obesity |
| *Aggregatibacter 736122 sp.* | 0.93 | 0.64–1.37 | 0.196 | 0.721 | 0.932 | Lower in central obesity |
| *Prevotella vespertina* | 1.07 | 0.73–1.58 | 0.199 | 0.725 | 0.932 | Higher in central obesity |
| *Fusobacterium C periodonticum D* | 1.07 | 0.71–1.63 | 0.214 | 0.732 | 0.932 | Higher in central obesity |
| *Cardiobacterium valvarum* | 1.07 | 0.73–1.56 | 0.195 | 0.734 | 0.932 | Higher in central obesity |
| *Treponema D amylovorum* | 1.07 | 0.73–1.56 | 0.193 | 0.734 | 0.932 | Higher in central obesity |
| *Leptotrichia A 993758 hongkongensis* | 0.94 | 0.63–1.39 | 0.200 | 0.736 | 0.932 | Lower in central obesity |
| *Streptococcus parasanguinis* | 1.06 | 0.72–1.57 | 0.200 | 0.740 | 0.932 | Higher in central obesity |
| *Streptococcus anginosus* | 1.07 | 0.71–1.60 | 0.205 | 0.744 | 0.932 | Higher in central obesity |
| *Stomatobaculum longum* | 1.07 | 0.71–1.61 | 0.210 | 0.744 | 0.932 | Higher in central obesity |
| *Haemophilus A paraphrohaemolyticus* | 1.06 | 0.72–1.57 | 0.199 | 0.745 | 0.932 | Higher in central obesity |
| *Alloscardovia omnicolens* | 1.06 | 0.72–1.57 | 0.198 | 0.751 | 0.934 | Higher in central obesity |
| *Prevotella oris* | 1.06 | 0.72–1.57 | 0.199 | 0.760 | 0.939 | Higher in central obesity |
| *Streptococcus intermedius* | 1.06 | 0.72–1.56 | 0.197 | 0.763 | 0.939 | Higher in central obesity |
| *Johnsonella ignava* | 1.06 | 0.72–1.56 | 0.198 | 0.773 | 0.944 | Higher in central obesity |
| *Gemella sanguinis* | 1.04 | 0.73–1.50 | 0.184 | 0.780 | 0.944 | Higher in central obesity |
| *Limosilactobacillus sp.* | 0.95 | 0.65–1.39 | 0.194 | 0.781 | 0.944 | Lower in central obesity |
| *Rothia mucilaginosa* | 1.05 | 0.72–1.53 | 0.192 | 0.785 | 0.944 | Higher in central obesity |
| *Bulleidia intestinalis* | 0.95 | 0.64–1.42 | 0.203 | 0.798 | 0.948 | Lower in central obesity |
| *Centipeda sp.* | 0.95 | 0.65–1.41 | 0.198 | 0.805 | 0.948 | Lower in central obesity |
| *Arachnia propionica* | 1.05 | 0.71–1.54 | 0.196 | 0.810 | 0.948 | Higher in central obesity |
| *Streptococcus gordonii* | 0.96 | 0.64–1.42 | 0.201 | 0.813 | 0.948 | Lower in central obesity |
| *Treponema C maltophilum* | 1.04 | 0.72–1.52 | 0.191 | 0.814 | 0.948 | Higher in central obesity |
| *Fudania jinshanensis* | 1.05 | 0.71–1.55 | 0.200 | 0.817 | 0.948 | Higher in central obesity |
| *Veillonella A rogosae* | 1.04 | 0.71–1.54 | 0.198 | 0.820 | 0.948 | Higher in central obesity |
| *Streptococcus massiliensis* | 1.04 | 0.72–1.51 | 0.189 | 0.828 | 0.948 | Higher in central obesity |
| *Nanosyncoccus sp007845165* | 1.04 | 0.71–1.53 | 0.197 | 0.829 | 0.948 | Higher in central obesity |
| *Butyrivibrio A 168226 sp.* | 1.04 | 0.70–1.53 | 0.201 | 0.859 | 0.978 | Higher in central obesity |
| *Prevotella salivae* | 0.97 | 0.66–1.42 | 0.195 | 0.871 | 0.981 | Lower in central obesity |
| *Bulleidia moorei* | 1.03 | 0.69–1.54 | 0.205 | 0.878 | 0.981 | Higher in central obesity |
| *Cryptobacterium curtum* | 0.97 | 0.66–1.42 | 0.194 | 0.880 | 0.981 | Lower in central obesity |
| *Leptotrichia A 993758 hofstadii* | 0.97 | 0.65–1.44 | 0.203 | 0.880 | 0.981 | Lower in central obesity |
| *Oribacterium asaccharolyticum* | 1.03 | 0.68–1.55 | 0.210 | 0.889 | 0.985 | Higher in central obesity |
| *Centipeda periodontii* | 1.02 | 0.68–1.53 | 0.206 | 0.903 | 0.987 | Higher in central obesity |
| *Rothia sp001808955* | 1.02 | 0.68–1.55 | 0.213 | 0.903 | 0.987 | Higher in central obesity |
| *Corynebacterium sp.* | 0.98 | 0.68–1.42 | 0.189 | 0.904 | 0.987 | Lower in central obesity |
| *Treponema B 986141 putidum* | 0.98 | 0.67–1.43 | 0.193 | 0.911 | 0.990 | Lower in central obesity |
| *Peptostreptococcus stomatis* | 0.98 | 0.67–1.45 | 0.197 | 0.923 | 0.993 | Lower in central obesity |
| *Capnocytophaga ochracea* | 0.99 | 0.67–1.45 | 0.199 | 0.939 | 0.993 | Lower in central obesity |
| *Capnocytophaga endodontalis* | 0.99 | 0.67–1.45 | 0.196 | 0.939 | 0.993 | Lower in central obesity |
| *Limosilactobacillus fermentum* | 1.01 | 0.69–1.50 | 0.199 | 0.947 | 0.993 | Higher in central obesity |
| *Slackia A exigua* | 0.99 | 0.66–1.47 | 0.202 | 0.950 | 0.993 | Lower in central obesity |
| *Nanosynbacter sp.* | 1.01 | 0.70–1.46 | 0.187 | 0.954 | 0.993 | Higher in central obesity |
| *Campylobacter B sp.* | 1.01 | 0.69–1.48 | 0.195 | 0.954 | 0.993 | Higher in central obesity |
| *Neisseria sp000186165* | 1.01 | 0.69–1.47 | 0.191 | 0.956 | 0.993 | Higher in central obesity |
| *Lachnoanaerobaculum orale* | 1.01 | 0.67–1.53 | 0.213 | 0.958 | 0.993 | Higher in central obesity |
| *Schaalia odontolytica* | 0.99 | 0.68–1.45 | 0.195 | 0.960 | 0.993 | Lower in central obesity |
| *Mogibacterium diversum* | 1.00 | 0.66–1.49 | 0.207 | 0.987 | 0.997 | Lower in central obesity |
| *Prevotella loescheii* | 1.00 | 0.68–1.48 | 0.197 | 0.989 | 0.997 | Higher in central obesity |
| *Centipeda noxia* | 1.00 | 0.66–1.50 | 0.208 | 0.990 | 0.997 | Lower in central obesity |
| *Prevotella nigrescens* | 1.00 | 0.67–1.48 | 0.200 | 0.990 | 0.997 | Lower in central obesity |
| *Staphylococcus sp.* | 1.00 | 0.68–1.46 | 0.195 | 0.995 | 0.997 | Lower in central obesity |
| *Leptotrichia A 993758 shahii* | 1.00 | 0.68–1.48 | 0.200 | 0.996 | 0.997 | Lower in central obesity |
| *Moraxella C 651924 sp.* | 1.00 | 0.67–1.49 | 0.203 | 0.997 | 0.997 | Higher in central obesity |

**Table S3.** Confounder sensitivity of the 15 taxa with the smallest p-values in the fully adjusted Firth models. Minimal = sex and diabetes status; Behavioral = Minimal plus periodontal disease, smoking and sport frequency; Full = all eleven covariates. Each taxon was modelled individually within each set; p-values are penalized likelihood ratio tests (nominal, unadjusted for multiplicity).

| **index** | **Minimal: OR** | **Minimal: p** | **Behavioral: OR** | **Behavioral: p** | **Full: OR** | **Full: p** |
| --- | --- | --- | --- | --- | --- | --- |
| *Prevotella oralis* | 1.67 | 0.004 | 1.63 | 0.006 | 1.77 | 0.004 |
| *Streptococcus peroris* | 1.55 | 0.012 | 1.52 | 0.019 | 1.58 | 0.015 |
| *Anaeroglobus geminatus* | 1.48 | 0.026 | 1.43 | 0.043 | 1.55 | 0.020 |
| *Bifidobacterium dentium* | 1.29 | 0.149 | 1.36 | 0.089 | 1.49 | 0.036 |
| *Eggerthia catenaformis* | 1.36 | 0.078 | 1.43 | 0.054 | 1.47 | 0.039 |
| *Ralstonia pseudosolanacearum* | 1.30 | 0.137 | 1.28 | 0.152 | 1.45 | 0.048 |
| *Prevotella shahii* | 1.50 | 0.020 | 1.44 | 0.038 | 1.45 | 0.050 |
| *Leptotrichia A 993758 buccalis* | 1.29 | 0.153 | 1.27 | 0.195 | 1.48 | 0.050 |
| *Peptoanaerobacter sp.* | 1.50 | 0.024 | 1.50 | 0.027 | 1.46 | 0.053 |
| *Streptococcus vestibularis* | 1.34 | 0.125 | 1.29 | 0.171 | 1.46 | 0.059 |
| *Porphyromonas A 859423 sp.* | 1.44 | 0.038 | 1.43 | 0.043 | 1.42 | 0.061 |
| *Schwartzia succinivorans* | 1.33 | 0.108 | 1.32 | 0.122 | 1.40 | 0.071 |
| *Prevotella albensis* | 1.26 | 0.185 | 1.24 | 0.220 | 1.40 | 0.073 |
| *Haemophilus A sp.* | 1.28 | 0.158 | 1.25 | 0.223 | 1.43 | 0.076 |
| *Abiotrophia defectiva* | 1.38 | 0.076 | 1.32 | 0.133 | 1.42 | 0.078 |

**Table S4.** Detection prevalence and abundance among carriers for the six taxa carried forward. Detection = non-zero read count; detection was compared by Fisher’s exact test and relative abundance among carriers by Mann–Whitney U test. Read counts are raw per-participant counts; relative abundance is the proportion of reads within the 214-taxon table.

| **Taxon** | **Detected, central obesity n (%)** | **Detected, no central obesity n (%)** | **Fisher p** | **Abundance p (carriers)** | **Carriers n (%)** | **Median reads (carriers)** | **Range** | **Carriers with ≤10 reads** | **Median rel. abundance (%)** |
| --- | --- | --- | --- | --- | --- | --- | --- | --- | --- |
| *Prevotella oralis* | 28 (43.8) | 17 (22.1) | 0.007 | 0.752 | 45 (31.9) | 7 | 1.5–102 | 28 | 0.0042 |
| *Streptococcus peroris* | 29 (45.3) | 18 (23.4) | 0.007 | 0.242 | 47 (33.3) | 3 | 1–21 | 39 | 0.0030 |
| *Anaeroglobus geminatus* | 26 (40.6) | 18 (23.4) | 0.030 | 0.277 | 44 (31.2) | 13.75 | 1–1021 | 13 | 0.0077 |
| *Bifidobacterium dentium* | 23 (35.9) | 20 (26.0) | 0.270 | 0.290 | 43 (30.5) | 24 | 2–1807.5 | 10 | 0.0143 |
| *Eggerthia catenaformis* | 10 (15.6) | 5 (6.5) | 0.102 | 0.953 | 15 (10.6) | 9 | 3–79 | 9 | 0.0045 |
| *Prevotella shahii* | 28 (43.8) | 19 (24.7) | 0.020 | 0.229 | 47 (33.3) | 171 | 2–2579 | 3 | 0.1473 |

**Table S5.** Co-abundance partners of the six taxa carried forward: the five taxa most strongly correlated (Spearman ρ on relative abundance, 214-taxon table) with each. No taxon outside the panel exceeded |ρ| > 0.7 with any of the six; the strongest correlation was ρ = 0.62 (Prevotella shahii and Oribacterium sp.).

| **Leading taxon** | **Rank** | **Most strongly correlated taxon** | **Spearman ρ** | **Partner univariate OR** | **Partner univariate p** |
| --- | --- | --- | --- | --- | --- |
| *Prevotella oralis* | 1 | Treponema B 986141 denticola | 0.55 | 1.20 | 0.281 |
| *Prevotella oralis* | 2 | Fretibacterium fastidiosum | 0.54 | 1.23 | 0.226 |
| *Prevotella oralis* | 3 | Tannerella forsythia | 0.53 | 1.11 | 0.531 |
| *Prevotella oralis* | 4 | Prevotella intermedia | 0.51 | 1.23 | 0.220 |
| *Prevotella oralis* | 5 | Treponema D amylovorum | 0.50 | 1.04 | 0.804 |
| *Streptococcus peroris* | 1 | Prevotella scopos | 0.38 | 1.34 | 0.086 |
| *Streptococcus peroris* | 2 | Lachnoanaerobaculum sp. | 0.35 | 1.34 | 0.099 |
| *Streptococcus peroris* | 3 | Tannerella serpentiformis | 0.34 | 1.28 | 0.161 |
| *Streptococcus peroris* | 4 | Prevotella saccharolytica | 0.34 | 1.24 | 0.204 |
| *Streptococcus peroris* | 5 | Prevotella oris | 0.34 | 1.11 | 0.541 |
| *Anaeroglobus geminatus* | 1 | Actinomyces massiliensis | 0.59 | 1.08 | 0.640 |
| *Anaeroglobus geminatus* | 2 | Schwartzia succinivorans | 0.55 | 1.26 | 0.173 |
| *Anaeroglobus geminatus* | 3 | Actinomyces gerencseriae | 0.53 | 1.04 | 0.831 |
| *Anaeroglobus geminatus* | 4 | Actinomyces naeslundii | 0.53 | 1.05 | 0.787 |
| *Anaeroglobus geminatus* | 5 | Lancefieldella parvula | 0.51 | 1.04 | 0.836 |
| *Bifidobacterium dentium* | 1 | Cryptobacterium curtum | 0.58 | 0.91 | 0.562 |
| *Bifidobacterium dentium* | 2 | Olsenella H 405123 uli 405121 | 0.55 | 1.12 | 0.515 |
| *Bifidobacterium dentium* | 3 | Lactobacillus sp. | 0.54 | 0.95 | 0.754 |
| *Bifidobacterium dentium* | 4 | Prevotella denticola | 0.53 | 0.94 | 0.723 |
| *Bifidobacterium dentium* | 5 | Schwartzia succinivorans | 0.50 | 1.26 | 0.173 |
| *Eggerthia catenaformis* | 1 | Olsenella H 405123 uli 405121 | 0.58 | 1.12 | 0.515 |
| *Eggerthia catenaformis* | 2 | Actinomyces dentalis | 0.52 | 0.93 | 0.674 |
| *Eggerthia catenaformis* | 3 | Peptoanaerobacter stomatis | 0.48 | 1.23 | 0.226 |
| *Eggerthia catenaformis* | 4 | Cryptobacteroides sp. | 0.44 | 0.91 | 0.571 |
| *Eggerthia catenaformis* | 5 | Fretibacterium fastidiosum | 0.44 | 1.23 | 0.226 |
| *Prevotella shahii* | 1 | Oribacterium sp. | 0.62 | 1.38 | 0.068 |
| *Prevotella shahii* | 2 | Alloprevotella rava | 0.57 | 1.39 | 0.064 |
| *Prevotella shahii* | 3 | Peptostreptococcus stomatis | 0.56 | 1.10 | 0.567 |
| *Prevotella shahii* | 4 | GCA-2749205 sp. | 0.55 | 1.38 | 0.066 |
| *Prevotella shahii* | 5 | Lachnoanaerobaculum sp. | 0.51 | 1.34 | 0.099 |

**Table S6.** Sensitivity of the six taxa to the male waist circumference threshold. The primary definition (≥80 cm in females, ≥90 cm in males) yields 64 cases and 77 non-cases; applying the Europid adult male value of ≥94 cm yields 61 cases and 80 non-cases (three participants reclassified). Firth bias-reduced estimates adjusted for the full covariate set.

| **Taxon** | **Primary (≥90 cm males): OR** | **Primary: p** | **Sensitivity (≥94 cm males): OR (95% CI)** | **Sensitivity: p** | **Nominal p < 0.05 under both** |
| --- | --- | --- | --- | --- | --- |
| *Prevotella oralis* | 1.77 | 0.004 | 1.74 (1.16–2.62) | 0.005 | Yes |
| *Streptococcus peroris* | 1.58 | 0.015 | 1.62 (1.09–2.40) | 0.012 | Yes |
| *Anaeroglobus geminatus* | 1.55 | 0.020 | 1.52 (1.03–2.25) | 0.028 | Yes |
| *Bifidobacterium dentium* | 1.49 | 0.036 | 1.40 (0.94–2.06) | 0.083 | No |
| *Eggerthia catenaformis* | 1.47 | 0.039 | 1.36 (0.92–2.02) | 0.102 | No |
| *Prevotella shahii* | 1.45 | 0.050 | 1.48 (1.00–2.20) | 0.041 | Yes |

**Table S7.** Sensitivity of the six taxa to the normalization of the 214-taxon table. Primary: log₁₀(count + 1 × 10⁻⁶), standardized. Total-sum scaling: log₁₀(proportional abundance + 1 × 10⁻⁶), standardized. Centered log-ratio: log(count + 0.5) centered within participant, standardized. Firth bias-reduced estimates adjusted for the full covariate set; p-values are penalized likelihood ratio tests.

| **Taxon** | **Primary (log₁₀ count) OR (95% CI)** | **Primary (log₁₀ count) p** | **Total-sum scaling OR (95% CI)** | **Total-sum scaling p** | **Centered log-ratio OR (95% CI)** | **Centered log-ratio p** |
| --- | --- | --- | --- | --- | --- | --- |
| *Prevotella oralis* | 1.77 (1.17–2.65) | 0.004 | 1.73 (1.15–2.61) | 0.005 | 1.52 (1.01–2.28) | 0.034 |
| *Streptococcus peroris* | 1.58 (1.07–2.32) | 0.015 | 1.64 (1.09–2.47) | 0.012 | 1.19 (0.80–1.79) | 0.373 |
| *Anaeroglobus geminatus* | 1.55 (1.05–2.28) | 0.020 | 1.55 (1.05–2.28) | 0.018 | 1.39 (0.94–2.06) | 0.080 |
| *Bifidobacterium dentium* | 1.49 (1.01–2.21) | 0.036 | 1.41 (0.96–2.09) | 0.070 | 1.28 (0.87–1.89) | 0.189 |
| *Eggerthia catenaformis* | 1.47 (0.99–2.20) | 0.039 | 1.47 (0.98–2.21) | 0.042 | 1.06 (0.71–1.59) | 0.753 |
| *Prevotella shahii* | 1.45 (0.98–2.13) | 0.050 | 1.35 (0.92–1.99) | 0.109 | 1.28 (0.87–1.88) | 0.201 |
